# Pharmacological GSK3 inhibition reverses BBB permeability and neurological post-acute sequalae of COVID-19 in mice

**DOI:** 10.64898/2026.12.11.773329

**Authors:** Remy Martins-Goncalves, Avantika I. Ahiya, Melissa Ortiz, Ali A. Almousawi, Muskan Gupta, Ankita Senapati, Lissette Magana, Jalees Rehman, Patricia Bozza, Leon M. Tai, James C. Dodge, Justin M. Richner, Sarah E. Lutz

## Abstract

Neurological post-acute sequalae of COVID-19 (neuroPASC) cause chronic disability. The mechanisms are uncertain and potential therapeutic interventions are limited. However, it is recently reported that blood-brain barrier (BBB) permeability associates with cognitive impairment and neuroinflammation during and after SARS-CoV-2 infection. High cerebrovascular glycogen synthase kinase 3 (GSK3) activity is known to impair BBB function through mechanisms including Wnt/β-catenin pathway suppression in brain endothelial cells. Here, we report that BBB disruption (fibrinogen and CD3+/CD4+ lymphocyte infiltration of the brain) correlated with learning and memory deficits lasting for months after respiratory infection of C57BL/6 young adult mice with rSARS2-N501Y_MA30_. Mechanistically, brain endothelial β-catenin was suppressed, brain endothelial Caveolin-1 was upregulated, and microglial activation (Iba-1/CD68) was elevated. Next, we tested the efficacy of the CNS-penetrant GSK3 inhibitor SAR502250 in pretreatment and in therapeutic dosing paradigms. Strikingly, GSK3 inhibition restored BBB integrity by actions on the brain endothelial cell β-catenin/Caveolin-1 axis, and mitigated T lymphocyte CNS burden and microglial activation. Moreover, SAR502250 both prevented and reversed established neurocognitive impairment. These results support that pharmacologic approaches targeting GSK3 can mitigate BBB permeability, neuroinflammation, and cognitive impairment in neuroPASC.

**Key Points:**

- Cognitive impairment, blood-brain barrier (BBB) permeability, and suppression of brain endothelial cell beta-catenin persist for months after mild respiratory infection with mouse-adapted SARS-CoV-2 in immunocompetent adults
- Severity of neurological sequalae correlates to hippocampal biodistribution of CD4+ T lymphocytes and fibrinogen
- 8-day treatment with a small molecule GSK3beta inhibitor restores brain endothelial cell beta-catenin and BBB integrity to homeostatic levels
- 8-day treatment with a GSK3beta inhibitor reverses cognitive impairment and neuroinflammation

**Graphical Abstract:** 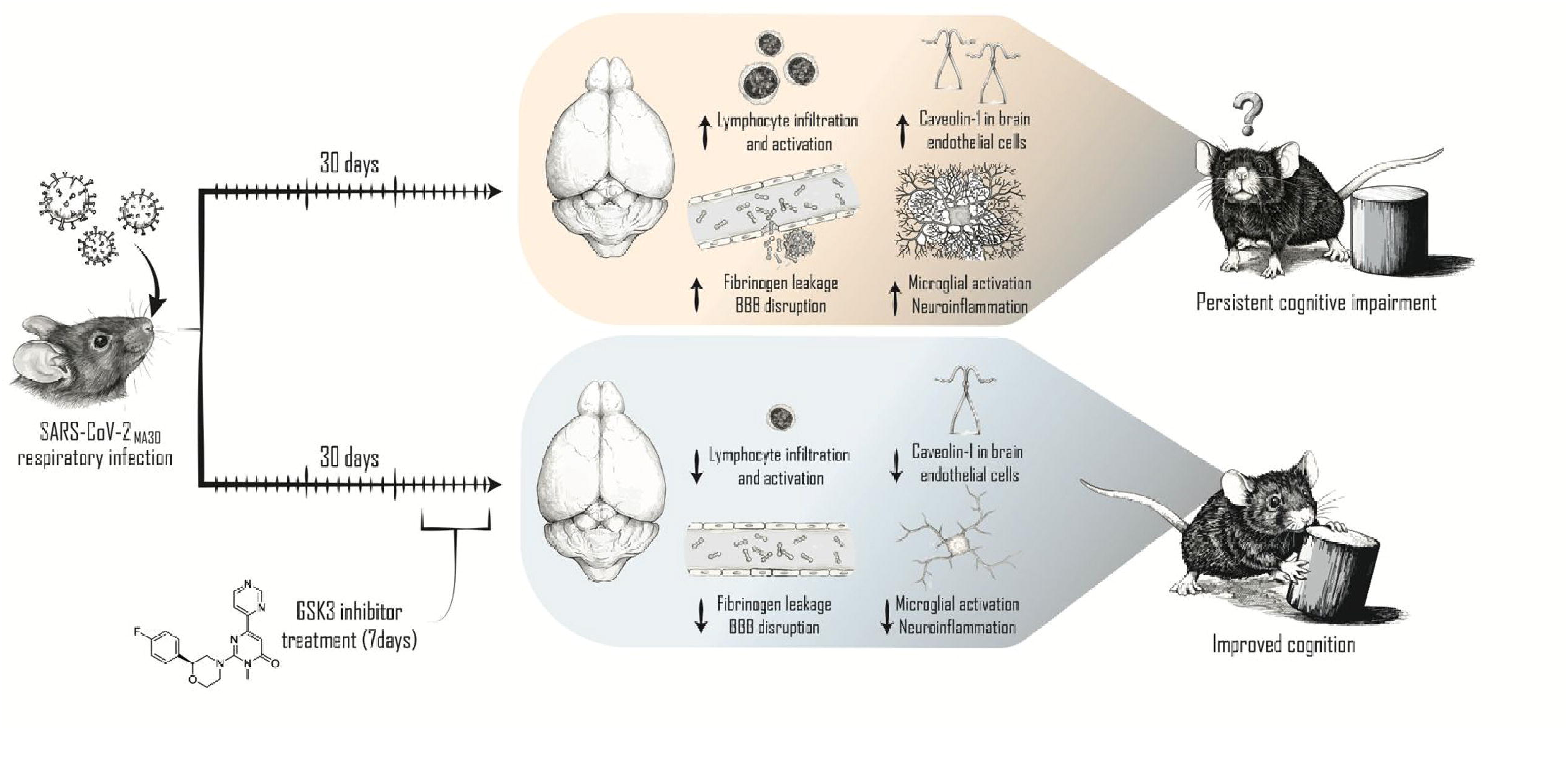

## Introduction

Neurological post-acute sequalae of COVID-19 (“neuroPASC” or “long COVID”) are an enduring public health problem ^1–7^. Indeed, between 7% and 30% of the population is currently estimated to experience neuroPASC ^1,4,8–10^. Longitudinal data suggests that neuroPASC is a chronic disease, with less than 20% experiencing spontaneous remission ^11,12^. The presentation of neuroPASC includes “brain fog”, cognitive deficits, attention deficit, anxiety and depression; accumulating evidence ties neuroPASC to cerebrovascular disease, neuroimmunologic pathology, and dementia ^10,13–17^. Neurologic presentation is associated with persistent structural and functional brain alterations ^18–20^. This echoes a broader observation that peripheral viral infections associate with neuroinflammation, cognitive impairment, and risk of dementia ^7,14,21–26^. Unfortunately, the mechanisms of neuroPASC are poorly understood, and therapeutic interventions are limited.

Multiple signaling pathways play a role in neuroPASC, with many cell types involved. It is important to begin to dissect pathway contributions and interactions that contribute to neuroinflammation and cognitive impairment in this disease. One approach is to use available compounds to determine the effect of individual pathways on disease-relevant mechanisms. Glycogen synthase kinase (GSK3) is incompletely explored in this disease. GSK3 inhibitors are proposed to limit SARS-CoV-2 replication ^27–29^ and are associated with better clinical outcomes when administered early in COVID-19 ^27,30–36^. Interestingly, one study found that COVID-19 patients treated early with the broad-spectrum GSK inhibitor lithium had lower levels of D-dimer, an indicator of thrombosis/vascular inflammation that is associated with neuroPASC, and had less frequent long term neurological effects ^31^. Although this data is consistent with the notion that GSK3 inhibition might improve neuroPASC, it remains unclear whether the potential benefit is mediated by reducing acute inflammation or by targeting mechanisms actively limiting post-acute recovery.

Central nervous system homeostasis is supported by the blood-brain barrier (BBB), which refers to properties of endothelial cells that selectively regulate vascular permeability to macromolecules and cells between the blood and the central nervous system ^37^. BBB permeability contributes to many neuroinflammatory and neurodegenerative diseases ^38,39^. BBB permeability can also contribute to neurological manifestation of peripheral infection by mechanisms such as promoting CD4+ T cell infiltration into the brain ^40^. BBB perturbations and neurovascular inflammation are strongly correlated with acute COVID-19 ^41–50^. SARS-CoV-2 proteins are sufficient to render the BBB permeable to fibrinogen and induce a potent neuroinflammatory response ^51^. We previously reported that strategies to bolster BBB function prevented neuropathology in acute COVID-19 mouse models ^52,53^. Interestingly, radiological evidence of BBB leakage months after SARS-CoV-2 infection positively correlated with cognitive impairment (“brain fog”) in PASC patients ^54^, suggesting that chronic BBB perturbations could contribute to ongoing neurologic symptoms in PASC. However, potential underlying mechanisms are unknown. Because loss of barrier integrity is a convergent feature of neuroinflammatory and neurodegenerative disease, better understanding the endothelial programs that sustain chronic BBB permeability is an important step towards the development of potential therapeutic interventions for a spectrum of diseases including neuroPASC.

GSK3 is a critical regulator of the BBB. GSK3 is the namesake member of the GSK3 destruction complex that phosphorylates beta-catenin, thereby triggering its proteolytic degradation ^55^. In brain endothelial cells, the GSK3 destruction complex suppresses Wnt/beta-catenin signaling and increases the transcytosis/permeability protein Caveolin-1^55–58^. Elevated endothelial cell Caveolin-1 induces BBB permeability^59–65^. Low GSK3 and high Wnt/beta-catenin signaling are required for BBB development and maintenance ^62,66–75^. Concordantly, high GSK3 activity and low Wnt/beta-catenin expression disrupts the BBB in neuroinflammatory and neurodegenerative conditions ^76–79^. Inhibition of the GSK3 destruction complex can improve BBB integrity ^62,66–75^. The role of GSK3b in neuroPASC has not been addressed.

Preclinical animal models have been established that enable mechanistic studies of neuroPASC. Respiratory inoculation of wild-type immunocompetent mice with mouse-adapted (MA) SARS-CoV-2 induces transient pulmonary infection, with detectable viral antigens being cleared from lung by 6 days post infection (DPI) ^80–82^. BBB permeability contributes to neuropathology and cognitive deficits in MA-SARS-CoV-2 infected mice during the acute phase (i.e. 5-6 DPI), which can be attenuated by cerebrovascular-targeted Wnt/beta-catenin pathway activation ^52,53^. Importantly, and consistent with the perdurance of neuroPASC in patients, recent studies establish that neuroinflammation, neuronal losses, microglial perturbation, and neurobehavioral deficits continue for up to 120 days post infection with MA-SARS-CoV-2 ^83,84^. Mechanisms by which BBB permeability continues into the post-acute period, and the extent to which it may contribute to the persistence of post-acute neuro/cognitive impairment after SARS-CoV-2 infection, are unknown.

In this study, we hypothesized that targeting GSK3 could mitigate BBB permeability, neuroinflammation, and neurological deficits in a mouse model of neuroPASC. First, we correlated the extent of BBB damage with neuroinflammation and cognitive impairment over time after infection with mouse-adapted SARS-CoV2 strain MA30. Next, we assessed the ability of a CNS-penetrant small molecule GSK3 inhibitor ^85^ to prevent development of signs of NeuroPASC. Finally, we tested the the extent to which a brief treatment with a small molecule GSK3 inhibitor could reverse established signs of NeuroPASC in the mouse model.

## Materials and Methods

### Viral Propagation

Mouse adapted SARS-CoV-2 strain SARS2-N501Y_MA30_ was obtained from BEI resources and propagated in vero-E6 cells (ATCC). Vero cells were passaged in DMEM with 10% Fetal Bovine Serum and Glutamax. Viral stocks were used after a single expansion to prevent genetic drift and inoculum variations.

### Mice and Viral Inoculations

Wild-type immunocompetent male and female C57Bl/6 mice 10 weeks of age were purchased from the Jackson Laboratory (000664). Equal numbers of male and female mice were used in the initial studies; only male mice were used in the drug treatment studies. Mice were housed on site in a specific-pathogen free barrier suite, and transferred to the Animal Biosafety Level 3 (ABSL3) facility at least 48 hours before inoculation. During experimentation animals were housed in microisolator cages equipped with HEPA filters (Allentown-BCU2) on a 12-hour light/dark cycle with ad libitum access to water and food. Mice were grouped by cage into mock-infection or SARS-CoV-2 infection groups. Mice were anesthetized with isoflurane and intranasally inoculated with 3000 FFU of saline or mouse adapted SARS-CoV-2_MA30_. Animals were provided ad libitum access to a palatable soft jelly complete maintenance diet (Clear H_2_O 93M). Mice with 20% weight loss were humanely euthanized that same day, incorporated into the mortality plot as deaths, and excluded from subsequent analysis. Mice were assigned alphanumeric codes so that investigators were blind to treatment groups throughout every step of tissue/sample preparation, processing, and analysis. The experimental unit is defined as one mouse. All animal studies were approved by the University of Illinois at Chicago Animal Care and Use Committee (23-120; 26-048) and Institutional Biosafety Committee (23-028; 24-015; 26-028).

### Drug and treatment regimen

The selective competitive inhibitor of human and mouse Glycogen Synthase Kinase-3 (GSK-3), (S)-2-(2-(4-fluorophenyl)mopholino)-1-methyl-[4,4’-bipyrimidin]-6(1H)-one, also known as SAR502250 (Sanofi Medical Chemistry) was used ^85^. Lyophilized drug was suspended in sterile injection water (Fujifilm Irvine Scientific) + 0.5% Tween 80 (Sigma Aldrich). 150uL of solution was injected intraperitoneally using 26G needles. Solutions were coded to maintain experimenter blindness to treatment groups. Animals received 0 (vehicle), 8, 24 or 72 mg/kg daily starting at either the infection day (0 days post infection, DPI) for prevention studies. Animals received 0 (vehicle), 8, 24 or 72 mg/kg daily starting at 23 DPI for reversal studies. On days of neurobehavioral testing, drugs were administered 2 hours prior to the start of testing. At the last day, the last dose was administered 2 hours prior to euthanasia at 30 DPI.

### Behavioral Assays

All behavior assays were performed inside a biosafety cabinet laminar flow hood inside the BSL3 facility. Rectangular plastic bins (33×48cm) with texturized bottom were used as the arena for Open Field and Novel Object Recognition (NOR) Assays. Behavioral assays were filmed by a wide-angle webcam (Logitech C920S) placed directly above the arena. Open field assay was performed at 5, 27, and 57 DPI; animals were placed in the arena and filmed during 10 minutes of exploration. For the familiarization phase, mice were introduced to two identical objects on 5, 28, or 58 DPI. Objects were equidistantly fixed in place by neodymium magnets. The NOR phase was conducted at 6, 29, or 59 DPI. For the NOR phase on day 29, animals were placed in the arena containing one familiar object and one new object and allowed to explore for 10 minutes. Videos were analyzed in ANY-maze V7.49 for automated and unbiased assessment of movement (to track the mouse head, body and tail to determine the distance traveled in inner and outer regions of the arena and immobility episodes in the open field assay) and object exploration (in the novel object recognition assay). Results of ANY-maze analysis were validated by 2 blinded observers.

### Immunostaining and Microscopy

Mice were anesthetized using isoflurane and transcardially perfused with cold sterile DPBS using a peristaltic pump at 6ml/min flow rate (World Precision Instruments 504011). Brains were dissected and transferred to 4% paraformaldehyde for 3 hours, washed with PBS 3 times and transferred to 30% sucrose for 24 hours. Brains were then embedded with Optimal Cutting Temperature embedding medium for frozen tissue specimens (Fisher 111000603). 20μm thick cryosections were obtained using a Leica CM3050 cryostat and blocked with PBS + 5% Normal Donkey Serum (Jackson Immunologicals 102644-006) + 0.1% Triton-X 100 for 2 hours. Primary antibodies were incubated overnight with PBS + 0.5% Normal Donkey Serum + 0.1% Triton-X 100 and included rabbit-anti mouse Iba-1 (Abcam 178847), Rat-anti mouse CD68 (Biolegend 137001), Goat-anti mouse CD31 (R&D AF3628), and sheep-anti mouse/human Fibrinogen (Biorad 44408004). Slides were then washed 4 times with PBS +0.1% Triton-X 100 for 10 minutes and incubated for 2 hours with PBS + 0.5% Normal Donkey Serum + 0.1% Triton-X 100 containing the secondary antibodies including Alexa Fluor 568 donkey-anti rabbit (ThermoFisher A10042), Alexa Fluor 488 chicken-anti rat (A21470), Alexa Fluor 594 donkey-anti goat (A11058) and Alexa Fluor 488 donkey-anti sheep (A11015).Slides were then washed 4 times with PBS +0.1% Triton-X 100 for 10 minutes, and finally with PBS for 10 minutes before being mounted using Vectashield Vibrance + DAPI (Vector Laboratories H-1800-10). Tilescan z-stacks of whole hippocampus were acquired at 20X using a Leica DMI8 microscope. Images were deconvolved (4 iterations) and exported using Leica Application Suite X (LASX-V3.7.1.21655) and quantifications were performed in FIJI (NIH).

### Dissociated brain microvasculature flow cytometry

Brain endothelial isolation was conducted according to a previously developed protocol ^86^. Dissected brains were first physically dissociated by chopping with a sterile razor followed by passaging through a 18G needle. Enzymatic digestion was conducted by incubation for 15 min at 37°C in RPMI-1640 media (GIBCO 11875085) containing 12U/ml of Papain (Worthington Biochemicals LK003178) and 200 U/mL of DNase (Worthington Biochemicals LK003172), followed by further dissociation via passaging through a 21G needle. Digested tissues were then subjected twice to differential gradient centrifugation in 8 mL of 25% BSA (Gemini 700-100P) suspended in HBSS to pellet microvessels. Isolated microvessels were then incubated for 1 hour at 37°C in M199 media containing 1 mg/mL of Collagenase (Roche-10269638001) and 200 U/mL of DNase (Worthington Biochemicals – LK003172) to obtain dissociated cells from the brain microvasculature. ACK solution was used to lyse red blood cells. Dissociated brain microvasculature cells were incubated with PBS + 0.5%BSA containing 1:200 Zombie NIR Fixable Viability Dye (Biolegend 423106) in the dark for 15 minutes, washed with PBS + 0.5%BSA, blocked with 1:2000 TruStain FcX (Biolegend 422301) for 15 minutes, and then incubated for 30 minutes with PBS + 0.5% BSA containing antibodies for extracellular targets, that included anti-mouse CD31-BV421 (Biolegend 102423), anti-mouse CD31-BV605 (Biolegend 102427), anti-mouse CD3-BV421 (Biolegend 100228), anti-mouse CD4-BV605 (BD 563151), anti-mouse CD8-PE (Biolegend 100707), anti-mouse CD69-PE (Biolegend 104507), anti-mouse CD69-APC (Biolegend 104513). Cells were then washed with PBS +0.5% BSA and fixed/permeabilized with Transcription Factor Perm/Fix Kit (BD 562574) according to the manufacturer. Cells were then incubated for 30 minutes with PBS + 0.5% BSA containing anti-mouse Caveolin-1-Alexa Fluor 647 (Cell Signaling 314115). Last, cells were resuspended in 150 uL of PBS+0.5%BSA. 100 uL was acquired using a CytoFLEX S (Beckman Coulter) cytometer. Analysis was performed using FlowJo V.10.10 (FlowJo) or Cytexpert V.2.6 (Beckman Coulter).

### Culture of brain microvascular endothelial cells

Dissociated brain endothelial cells were prepared from adult mouse brain as described in the previous paragraph and in ^86^. Dissociated brain endothelial cells were plated on growth surfaces treated sequentially with poly-d-lysine (10μg/mL Sigma P7280), fibronectin (50μg/ml Sigma F0895), collagen-I (50μg/ml Sigma C8919) and laminin (1.5μg/ml Sigma L2020). Cells were grown to 90% confluence before use.

## Statistical Analysis

Statistics were conducted using GraphPad Prism 10.4. Parametric pairwise comparisons used Student’s t-test, with Welch’s correction when variances were unequal. Grouped data were tested as indicated with one-way or two-way ANOVA with full effects model; significant interactions were compared as indicated by Tukey’s or Fisher’s LSD multiple comparisons tests. Survival curves were compared by Log-rank Mantel-Cox test. Correlations were conducted by Pearson’s analysis. Full statistical report is provided in the Supplementary Table.

## Results

### SARS-CoV-2 infection promotes long-term blood-brain barrier permeability, neuroinflammation, and neurobehavioral deficits

We established a mouse model in which transient respiratory infection with SARS-CoV-2 leads to long-lasting neurological and neuropathological changes. For this, we intranasally inoculated young adult immunocompetent C57Bl/6 male and female mice with 3×10^3^ FFU of mouse adapted SARS-CoV-2 strain MA30 (rSARS2-N501Y_MA30_) ^82^ (Figure 1A). This strain has been engineered from the Omicron strain to bind to the murine homolog of the viral entry receptor, ACE2, and sequentially passed through mice. Respiratory inoculation with SARS-CoV-2 MA30 infects ACE2 expressing cells, yielding acute, transient lung infection ^82,87^. MA30 has been used to study mechanisms of SARS-CoV-2 neuropathogenesis ^83,84^. In our study, we observed that infection induced transient weight loss (average, ∼12%) in the first week after infection; body weight returned to baseline by 8 dpi (Figure 1B). Mock infected mice gained weight throughout the study, which may be attributed to consumption of the nutritionally balanced jelly dietary supplement provided to all mice to encourage eating during sickness. Mortality was 30% in the first week post-infection and zero thereafter (Figure 1C). Weight change and mortality were similar in males and females (Supplementary Figure 1A-B).

**Figure 1.**
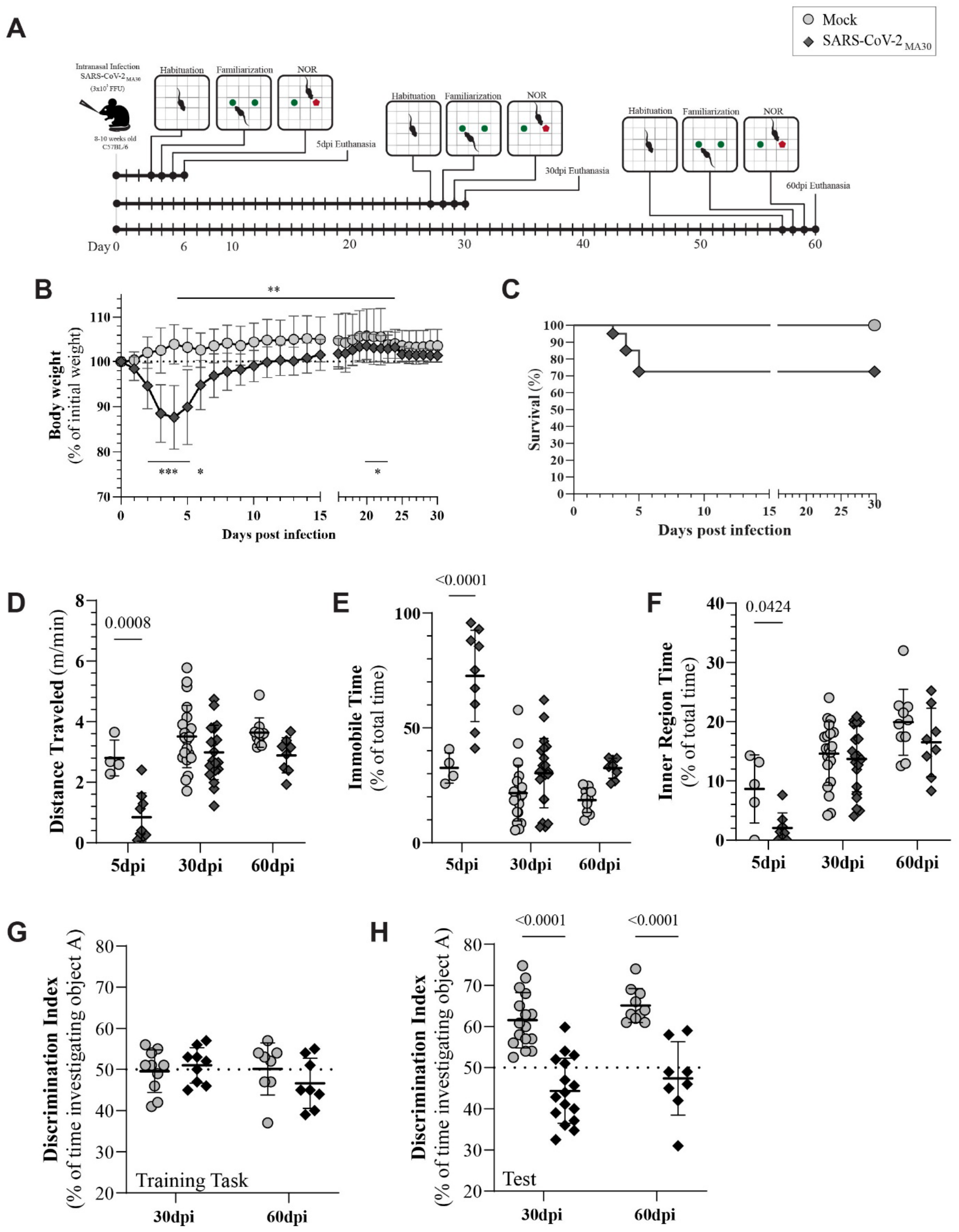
Respiratory infection with SARS-CoV-2 MA30 induces transient weight loss and persistent deficits of learning and memory in a mouse model of neuroPASC. **A)** 8- to 10-week-old wild-type C57BL/6 mice were intranasally inoculated with saline (mock) or 10^3^ FFU of SARS-CoV-2 MA30. Mice were neurobehaviorally tested and then euthanized at 5, 30, or 60 days post inoculation (DPI). **B)** Mixed model two-way ANOVA demonstrated significant effects of infection [F _(1, 74)_ = 48.24, *p* <0.0001], DPI [F _(4.353, 221.9)_ = 49.30, *p* <0.0001], and infection * DPI interaction [F _(4.353, 221.9)_ = 29.66, *p =* 0.1451] on body weight. Tukey’s multiple comparisons test revealed that infected mice demonstrated transient weight loss at 2-6 DPI (*p* <0.0001; maximum weight loss ∼12% at 4 DPI) and returned to baseline weight by 8 DPI. Mock infected mice gained ∼5% weight. **C)** Log-rank Mantel-Cox test demonstrated significant effect of infection on survival [Chi square 11.68, dF = 1, *p* = 0.0006]. **D)** In the open field test, two-way ANOVA demonstrated significant effect of infection [F _(1, 68)_ = 21.32, *p* <0.0001], DPI [F _(2, 68)_ = 13.29, *p* <0.0001], and infection*DPI interaction [F _(2, 68)_ = 3.140, *p* = 0.0496] on voluntary locomotion. Sidak’s test revealed that infected mice traveled less than mock infected mice at 5 DPI, consistent with transient acute sickness behavior (*p* = 0.0008). **E)** In the open field test, two way ANOVA demonstrated significant effect of infection [F _(1, 68)_ = 34.74, *p* <0.0001], DPI [F _(2, 68)_ = 20.19, *p* <0.0001] and infection*DPI interaction [F _(2, 68)_ = 6.547, *p* = 0.0025] on immobile (stationary) time. Sidak’s test revealed this was driven by immobile time in infected mice at 5 DPI (*p* <0.0001), consistent with transient acute sickness behavior. **F)** Center avoidance, a behavior correlated with anxiety-like phenotype, was determined by two way ANOVA to be significantly impacted by DPI [F _(2, 44)_ = 31.70, *p* <0.0001] and infection*DPI interaction [F _(2, 44)_ = 3.765, *p* = 0.0310]. Sidak’s test revealed significant center avoidance at 5 DPI (*p* = 0.0424), consistent with transient acute sickness behavior. **G-H)** The novel object recognition (NOR) task takes advantage of the intrinsic preference for novelty. The NOR discrimination index is the ratio of novel/total object total investigation time, with >50% indicating successful learning and memory. In the familiarization (training) phase (G), identical objects were similarly explored. In the NOR testing phase (H), mixed model two way ANOVA demonstrated significant effect of infection [F _(1, 46)_ = 68.50, *p* <0.0001]. Fishers LSD test revealed that infected mice had significant impairment in learning/memory at 30 DPI (*p* <0.0001) and 60 DPI (*p* <0.0001).

Cognitive impairment is a common and debilitating neurological symptom experienced by neuroPASC patients ^10,15–17^. We probed for neurobehavioral impairment at time points reflecting acute infection (5 dpi) and neuroPASC (30 and 60 dpi) (Figure 1A). In the open field test, reduced voluntary locomotion, increased immobile time, and decreased time spent in the inner region were significant at 5 dpi but fully recovered at 30 DPI and 60 DPI (Figure 1D-F). These findings are consistent with acute, transient sickness behavior after respiratory infection with SARS-CoV-2 MA30. To assess learning and memory, we used the novel object recognition task (NOR). NOR was not conducted at 5 dpi because of the confounding effects of inactivity and center avoidance during acute sickness. As expected, during the training task (Figure 1G), discrimination index was ∼50%, indicating no bias between identical objects. During the NOR task, SARS-CoV-2 MA30 infected mice demonstrated impaired preference for the novel object at 30 dpi and at 60 dpi (Figure 1H). Neurobehavioral changes were similar in males and females (Supplementary Figure 1C-D). These data support that voluntary locomotive behavior is impaired during acute illness and recovers over time, whereas cognitive performance remains impaired at 30 dpi and at 60 dpi.

In neuroPASC patients, BBB permeability correlates with cognitive impairment ^54^. We measured extent of BBB permeability in SARS-CoV-2 MA30 infected mice. Indicators of changes to BBB permeability include increased brain EC Caveolin-1 and infiltration of leukocytes from the blood to the brain. We isolated and dissociated the brain microvasculature and associated cells, and evaluated endothelial Cav1 and the presence of lymphocytes though flow cytometry (Figure 2). We observed brain endothelial Cav-1 ∼doubled at 5dpi and remained elevated at 30dpi and 60dpi (Figure 2A-G). The extent of brain endothelial cell Cav-1 inversely correlated with learning/memory performance in individual mice (Supplemental Figure 3A). Cav-1 in brain endothelial cells contributes to leukocyte BBB transmigration ^52,88^. Concordantly, CD3^+^ lymphocytes were increased in the brain microvasculature at 5, 30, and 60 dpi (Figure 2H-J). These CD3+ T cells were predominantly CD4+, not CD8^+^ (Figure 2K-L and Supplementary Figure 2A). CD4+ T cell density correlated with endothelial Caveolin-1 (Supplemental Figure 3B). Additionally, we found that infiltrating CD4^+^ lymphocytes display increased surface expression of CD69 (Supplemental Figure 2B-C), a C-type lectin receptor that is upregulated upon lymphocyte activation. Learning/memory performance negatively correlated with CD3^+^/CD4^+^ lymphocytes in the CNS and their surface expression of CD69 (Supplementary Figure 3C-D). These data are consistent with the possibility that infiltration of activated CD4+ T cells into the CNS during neuroPASC contributes to learning/memory deficits.

**Figure 2.**
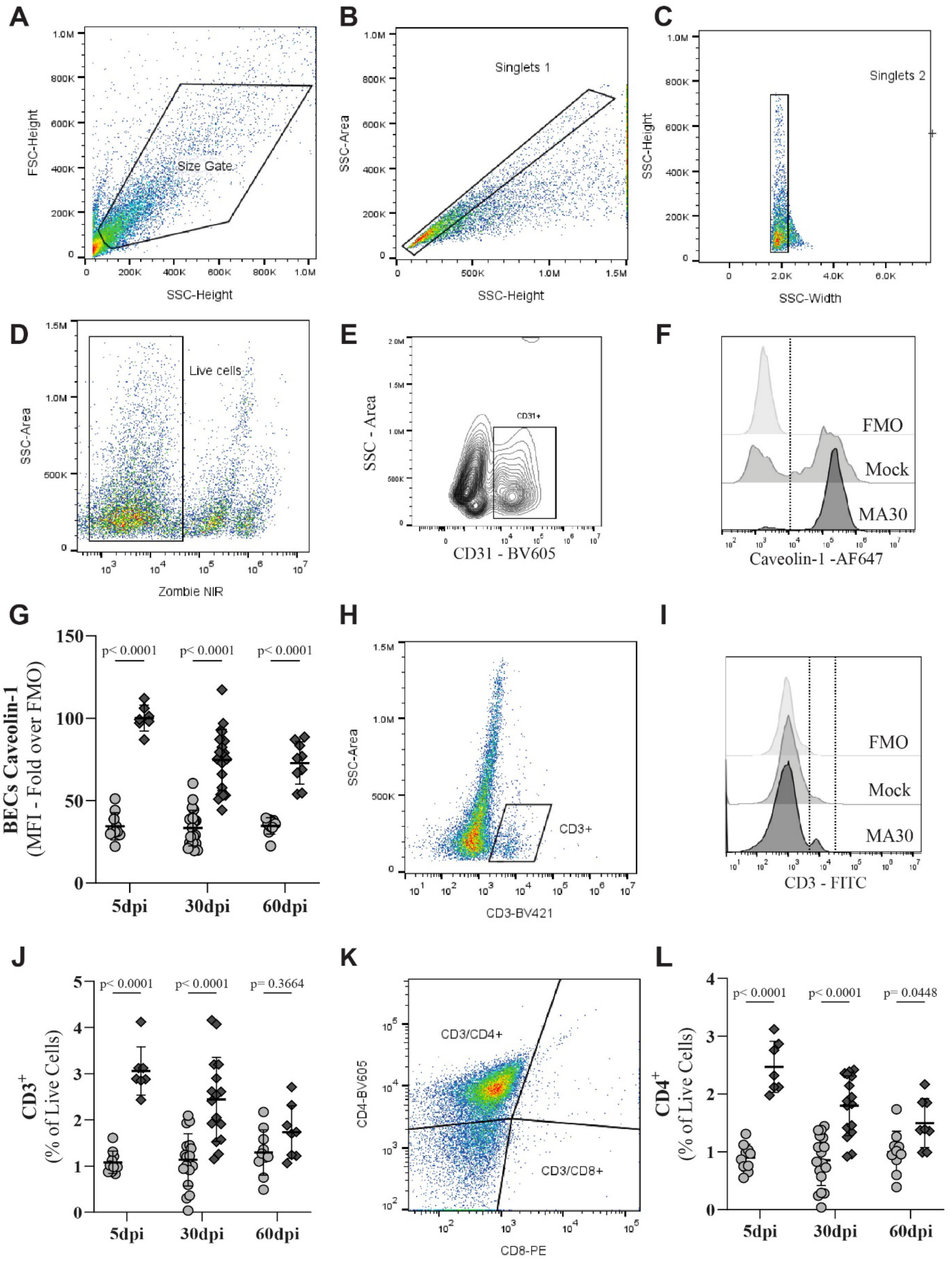
Persistently elevated cerebrovascular caveolin-1 and T cells in the MA30 neuroPASC mouse model. **A-D)** Brain microvasculature was isolated, dissociated, and prepared for flow cytometry. Cells were gated for size and singlets and vital dye exclusion. **E)** Live cells positive for CD31 were identified as brain endothelial. **F-G)** Histogram and quantification of brain endothelial cell Caveolin-1. FMO indicates fluorescence minus one negative control. Mixed model two-way ANOVA demonstrated significant effect of infection [F _(1, 72)_ = 239.4, *p* <0.0001], days post infection (DPI) [F _(2, 72)_ = 7.158, *p* = 0.0015], and infection*DPI interaction [F _(2, 72)_ = 6.608, *p* = 0.0023]. Sidak’s multiple comparisons test revealed significantly elevated Caveolin-1 in brain endothelial cells at 5, 30, and 60 DPI (*p* <0.0001). **H-J)** Flow cytometry of CD3+ T cells in the brain microvascular enriched fraction. Two-way ANOVA demonstrated significant effect of infection [F _(1, 63)_ = 61.08, *p* <0.0001], DPI [F _(2, 63)_ = 3.401, *p* = 0.0396], and infection*DPI interaction [F _(2, 63)_ = 6.600, *p* = 0.0025] on CD3+ T cells associated with the brain microvasculature. Sidak’s multiple comparisons test revealed that infection elevated brain microvascular CD3+ T cells at 5 and at 30 DPI (*p* <0.0001). **K-L)** Live CD3 cells were assessed for CD4 and CD8. Two-way ANOVA demonstrated significant effect of infection [F _(1, 63)_ = 86.37, *p* <0.0001], DPI [F _(2, 63)_ = 5.376, *p* = 0.0070], and infection*DPI interaction [F _(2, 63)_ = 6.857, *p* = 0.0020]. Sidak’s test revealed that CD4+ T cells were elevated in brain microvasculature of infected mice at 5 DPI (*p* <0.0001), 30 DPI (*p* <0.0001), and 60 DPI (*p* = 0.0448).

We then probed the CNS for BBB permeability as evidenced by CNS infiltration of blood-borne macromolecules. Through immunostaining, we found that SARS-CoV-2 infection promoted increased CNS fibrinogen (Figure 3A-E) at 5, 30 and 60 dpi. The fibrinogen burden was similar across neuroanatomic subregions including hippocampal CA1, CA2/3, dentate gyrus, and corpus callosum (Supplementary Figure 4). These data support that SARS-CoV-2 infection promotes long-lasting BBB permeability to proinflammatory blood macromolecules.

**Figure 3.**
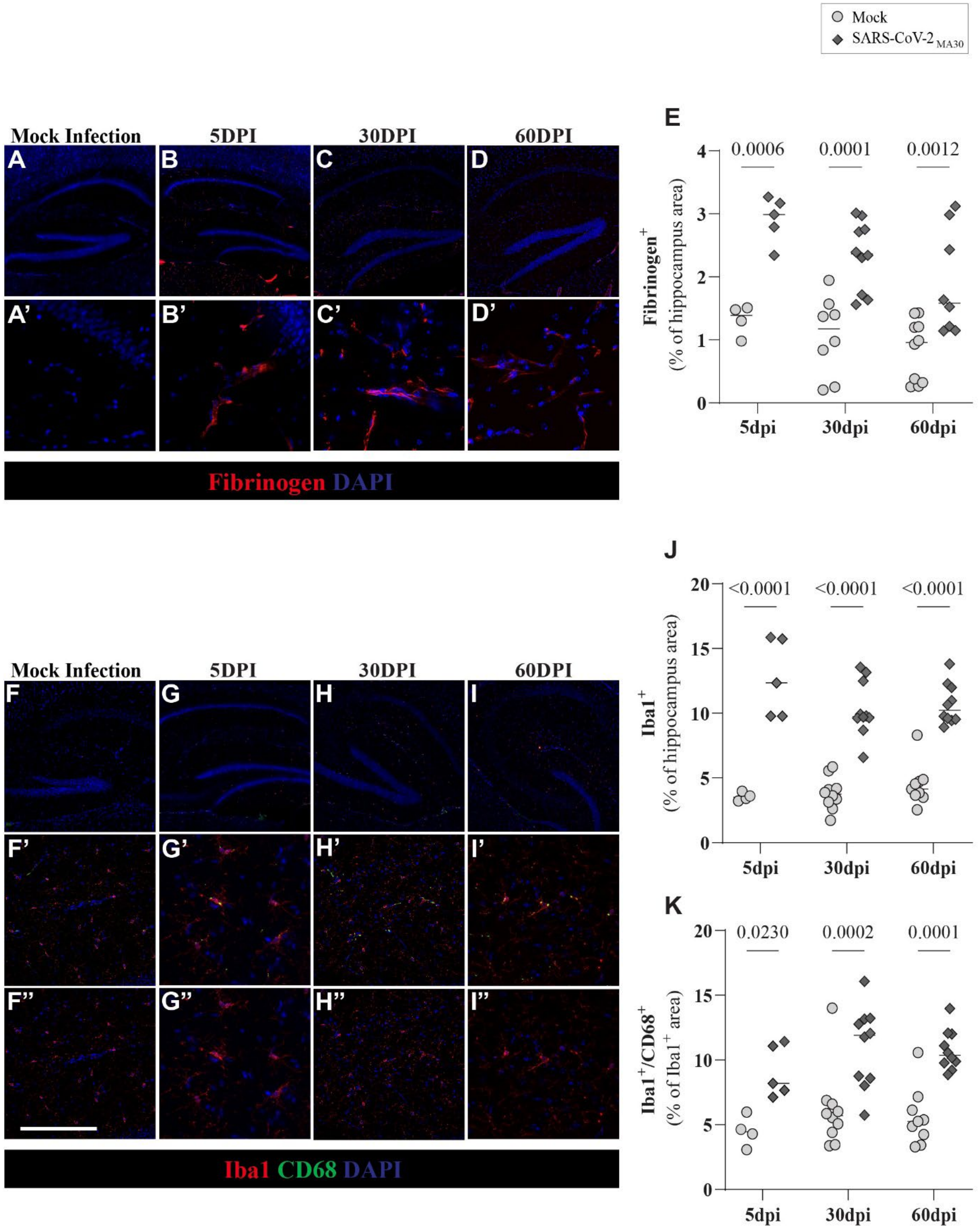
Persistent neuroinflammation in the MA30 neuroPASC mouse model. **A-D)** Immunostaining for fibrinogen (red) and DAPI (blue) in the hippocampus of mock infected (A) and SARS-CoV-2 MA30 infected mice at 5 DPI (B), 30 DPI (C), and 60 DPI (D). **E)** Quantification of the area of fibrinogen staining in the hippocampus. Two-way ANOVA demonstrated significant effect of infection [F _(1, 22)_ = 83.86, *p* <0.0001] and DPI [F _(2, 22)_ = 27.90, *p* <0.0001]. Sidak’s multiple comparisons test revealed that fibrinogen was elevated in the brains of infected mice as compared to mock mice at 5 DPI (*p* = 0.0006), 30 DPI (*p* <0.0001), and 60 DPI (*p* = 0.0012). **F-I)** Immunostaining for Iba1(red), CD68 (green), and DAPI (blue) in the hippocampus of mock infected (F) and SARS-CoV-2 MA30 infected mice at 5 DPI (G), 30 DPI (H), and 60 DPI (I). Heightened expression of the endosomal/lysosomal protein CD68 in Iba1+ microglia is associated with microglial reactivity. **J)** Two-way ANOVA demonstrated significant effect of infection [F _(1, 42)_ = 158.8, *p* <0.0001] on Iba1+ area. Sidak’s test revealed that Iba1+ area was increased in the brains of infected mice at 5 DPI (*p* <0.0001), 30 DPI (*p* <0.0001), and 60 DPI (*p* <0.0001). **K)** Two-way ANOVA demonstrated significant effect of infection [F _(1, 43)_ = 42.13, *p* <0.0001] on CD68+ area within Iba1+ mask. Sidak’s test revealed that CD68+Iba1+ area was increased in the brains of infected mice as compared to mock mice at 5 DPI (*p* = 0.0333), 30 DPI (*p* = 0.0003), and 60 DPI (*p* <0.0001). Scale bars are 200 μm (A-D, F-I), 20 μm (A-D’) or 50 μm (F’-I”).

BBB permeability to macromolecules including fibrinogen can induce microglial activation. We next assessed microglial activation after respiratory infection with SARS-CoV-2 MA30. We performed immunostaining to evaluate Iba-1, a marker of microglia and macrophage, and of CD68, a lysosomal marker associated with phagocytic activity. We found increased Iba1^+^ immunoreactivity in hippocampus at 5, 30 and 60dpi (Figure 3F-J). Concordantly, we observed increased colocalization of Iba1 with CD68 (Figure 3K), supporting that SARS-CoV-2 infection can cause long-term microglial activation and neuroinflammation. Microglial reactivity as evidenced by Iba1 and CD68+ Iba1+ cells was similar across neuroanatomic regions including hippocampal CA1, CA2/3, dentate gyrus, and corpus callosum (Supplementary Figure 4). We also observed that microglial expression of Iba1, and colocalization of Iba1 and CD68, positively correlate with levels of fibrinogen detected in the hippocampus (Supplementary Figure 3E-F). Increased vascular fibrinogen deposition and impaired fibrinolysis have previously been described in COVID-19 patients ^89,90^. Additionally, fibrinogen has been shown to interact with SARS-CoV-2 spike protein ^51,91^, resulting in fibrin amyloids with increased resistance to fibrinolysis and elevated pro-inflammatory potential that can drive microglial activation and neuroinflammation. This data supports that increased CNS fibrinogen associated with BBB permeability relates to the persistence of neuroinflammation after SARS-CoV-2 infection.

### GSK3 inhibition *prevents* the development of long-term cognitive impairment, lymphocyte infiltration and microglial activation after SARS-CoV-2_MA30_ infection

GSK3beta is a pleotropic kinase with a notable role in destabilizing the BBB. To understand if GSK3beta inhibition during acute infection could prevent the development of BBB disruption and long-term neurological alteration caused by SARS-CoV-2_MA30_ infection, we first assessed a prophylactic treatment regimen of the CNS-penetrant selective ATP competitive GSK3 inhibitor SAR502250 ^85^. Male mice infected with 10^3^ FFU SARS-CoV-2_MA30_ received intraperitoneal injection of 8, 24 or 72 mg/kg/day of SAR502250 or vehicle starting on infection day (0 dpi), and lasting up to 30 dpi. Prior to euthanasia animals were subjected to open field and novel object recognition behavioral assays (Figure 4A). None of the tested doses significantly impacted weight loss (Figure 4B, C).

**Figure 4.**
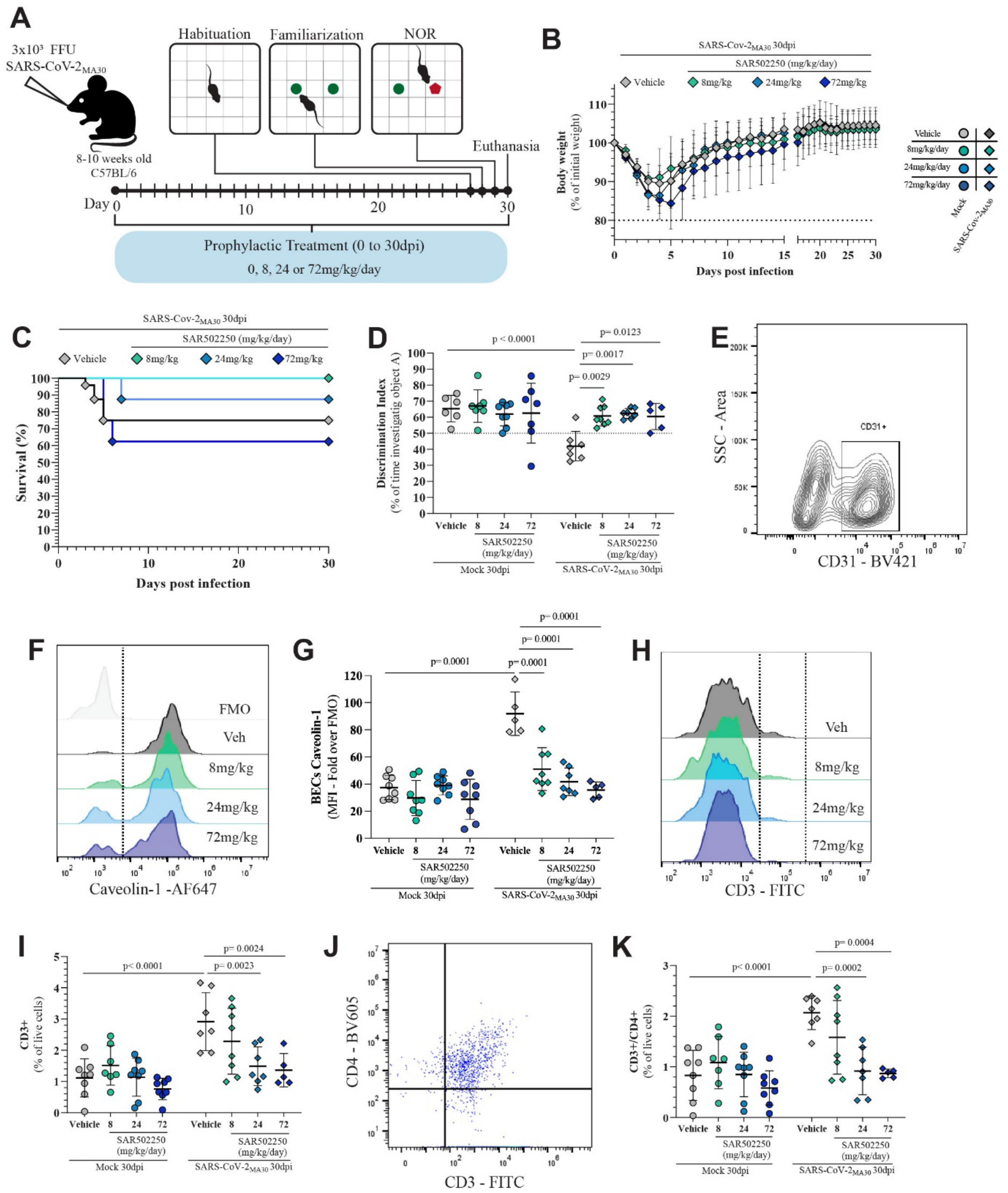
Prophylactic treatment with SAR502250 prevents memory impairment, neurovascular inflammation, and T cell burden in the brain in the MA30 neuroPASC mouse model. **A)** Eight to 10 week old C57BL/6 mice intranasally infected with 10^3^ FFU OF SARS-CoV-2 MA30 received 8, 24 or 72mg/kg/day of SAR502250 or vehicle daily from infection day (0 DPI) to 30 DPI. Behavioral tests were conducted at 29 DPI and euthanasia at 30 DPI. **B)** Graph depicting body weight. Two way ANOVA demonstrated a significant effect of DPI [F _(30, 746)_ = 35.32, *p* <0.0001] and treatment [F _(3, 746)_ = 7.306, *p* <0.0001] on weight loss in infected mice. Sidak’s test revealed that transient weight loss in infected mice was significant at 2-6 DPI (*p* <0.0001) and 7 DPI (*p* = 0.0003). Sidak’s test revealed the treatment effect was driven by greater weight loss in the 72mg/kg/day group at 5-6 DPI (*p <*0.05). **C)** Log-rank Mantel-Cox test demonstrated significant effect of infection on survival [Chi square 17.16, dF = 1, *p* <0.0001]. **D)** The novel object recognition discrimination index is the ratio of novel/total object total investigation time, with >50% indicating successful learning and memory. Two way ANOVA demonstrated a significant effect of infection [F _(1, 47)_ = 8.572, *p* = 0.0052], drug [F _(3, 47)_ = 2.868, *p* = 0.0464], and infection*drug interaction [F _(3, 47)_ = 3.964, *p* = 0.0134]. Mock-infected mice (left) have >50% average discrimination index. Tukey’s test revealed that neuroPASC worsened performance in mice treated with vehicle (*p* <0.0001). Tukey’s test further revealed that within infected mice, all SAR502250 doses restored NOR discrimination (8 mg/kg/day: *p* = 0.0029; 24 mg/kg/day: *p* = 0.0017; 72 mg/kg/day: *p* = 0.0123). **E-G)** Flow cytometry and quantification of Cav-1 within CD31+ brain endothelial cells. FMO = fluorescence minus one negative control. Two way ANOVA demonstrated significant effect of infection [F _(1, 49)_ = 42.96, *p* <0.0001], drug [F _(3, 49)_ = 16.79, *p* <0.0001], and infection*drug interaction [F _(3, 49)_ = 12.15, *p* <0.0001]. Tukey’s test revealed that brain endothelial cells in neuroPASC mice had elevated Cav-1 (*p* <0.0001). Tukey’s test further revealed that all SAR502250 doses reduced brain endothelial cell Cav-1 in infected mice (*p* <0.0001). **H-I)** Histogram and quantification of brain microvascular associated CD3+ T cells. Two-way ANOVA demonstrated significant effect of infection [F _(1, 50)_ = 22.22, *p* <0.0001], drug [F _(3, 50)_ = 5.864, *p* =0.0016], and infection*drug interaction [F _(3, 50)_ = 3.013, *p* =0.0386]. Tukey’s test revealed that neuroPASC increased brain microvascular CD3+ T cells (*p* <0.0001) and SAR502250 significantly reduced brain microvascular CD3+ T cell burden [right: 24 mg/kg/day (*p* = 0.0023), 72 mg/kg/day (*p* = 0.0024)].

Importantly, prophylactic 30-day treatment with SAR502250 prevented the learning/behavior deficits observed in the NOR assays in the MA30 neuroPASC mouse model, at all doses studied (Figure 4D). SAR502250 did not impair object exploration and had minimal impact on voluntary locomotion in the open field assay (Supplementary Figure 5B-E).

We next sought to understand how 30-day treatment with SAR502250 impacted the neurovasculature and leukocyte infiltration. After perfusion, physical dissociation of the brain and gradient isolation and dissociation of the brain microvascular cellular components were stained for flow cytometry. Interestingly, 30-day treatment with SAR502250 prevented infection-induced upregulation of brain endothelial cell Caveolin-1 (Figure 4 E-G). Treatment with 72 mg/kg/day prevented infection-induced CNS influx of CD3^+^ lymphocytes (Figure 4H-I), and both 24 and 72 mg/kg/day prevented infection-induced CNS CD4^+^ lymphocytes at 30dpi (Figure 4J-K). These results support the importance of the GSK3 pathway as a critical negative regulator of BBB integrity and function through targets including Caveolin-1. Moreover, we found a negative correlation between brain endothelial cell Caveolin-1 and learning/memory (Supplementary Figure 5F), and a positive correlation between brain endothelial cell Caveolin-1 and CD3+ and CD4+ T cells in the brain microvasculature (Supplementary Figure 5G-H). This supports upregulation of BBB caveolin-1 dependent transcytosis as a potential contributor to the BBB interactions with lymphocytes detected 30 days after infection.

We then assessed the effect of 30-day treatment with SAR502250 on fibrinogen accumulation in the CNS, an indicator of BBB permeability to blood macromolecules. All doses of SAR502250 significantly reduced fibrinogen burden in the hippocampus of infected mice (Figure 5A-E). Next, we assessed the effect of 30-day treatment with SAR502250 on microglial area and activation. Both 24 and 72 mg/kg/day dosage regiments decreased hippocampal microglia (Iba1+) area, and all three dosage regiments significantly reduced hippocampal microglial reactivity (CD68+/Iba1+ area) (Figure 5F-K). Altogether this data suggests that inhibition of GSK3 concurrent with the inoculation with virus preserves blood brain barrier integrity and prevents the development of the long-lasting neuroinflammation and cognitive impairment.

**Figure 5.**
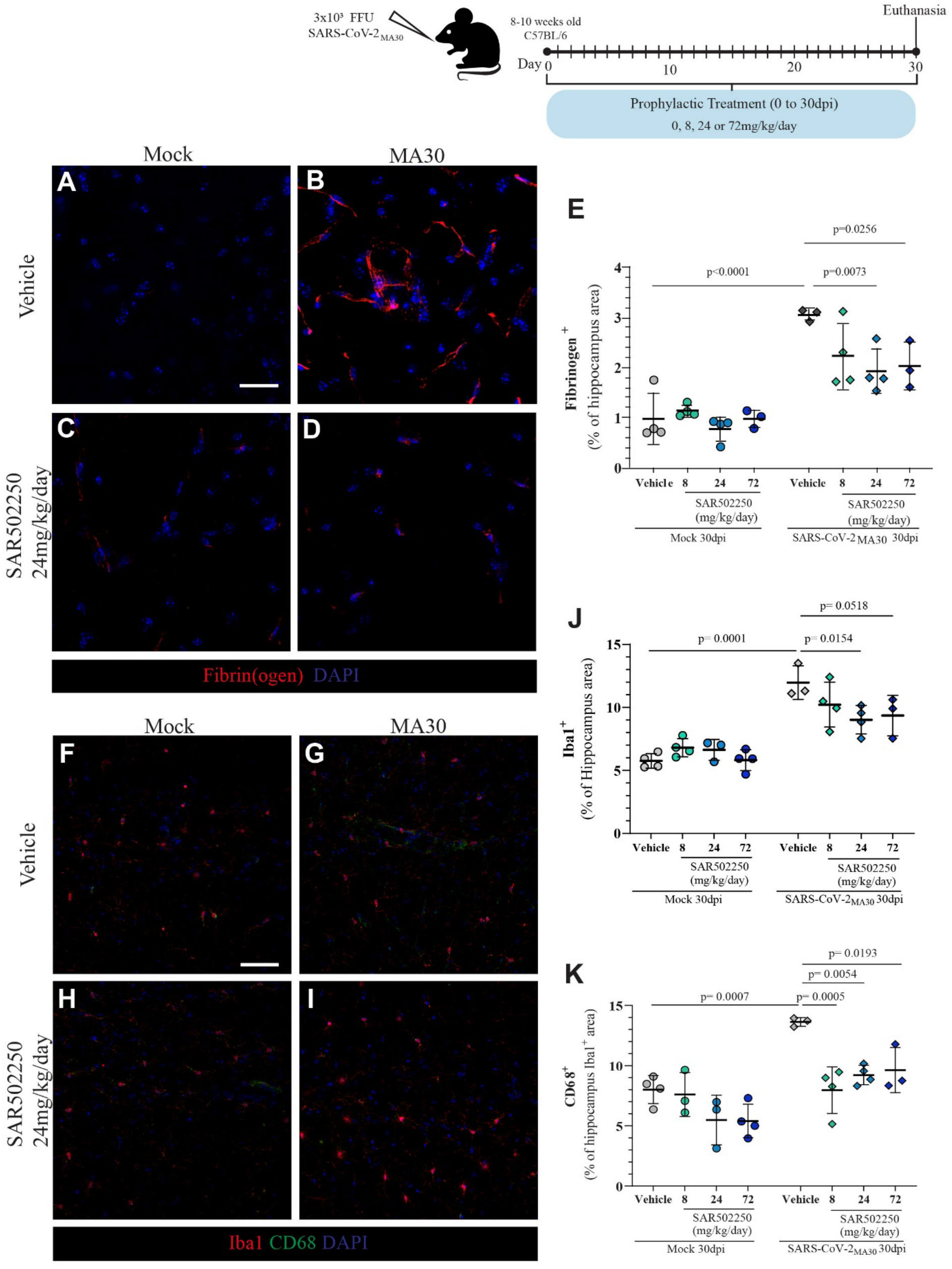
Prophylactic treatment with SAR502250 prevents fibrinogen accumulation and microglial activation in the MA30 neuroPASC mouse model. Eight to 10 week old C57BL/6 mice were intranasally infected with 10^3^ FFU OF SARS-CoV-2 MA30. Mice received daily 8, 24 or 72mg/kg/day of SAR502250 or vehicle from infection day (0 DPI) to 30 DPI and euthanized at 30DPI. **A-D)** Immunostaining for fibrinogen (red) and DAPI (blue) in the hippocampus of neuroPASC and mock infected mice. Accumulation of the blood protein fibrinogen in the CNS suggests BBB permeability. **E)** Quantification of hippocampus area immunopositive for fibrinogen. Two-way ANOVA demonstrated significant effect of infection [F _(3, 21)_ = 3.628, *p* = 0.0297] and drug [F _(1, 21)_ = 77.83, *p* <0.0001]. Tukey’s test revealed that neuroPASC mice had significantly more hippocampal fibrinogen than mock infected mice (*p* <0.0001). Tukey’s test further revealed that SAR502250 significantly mitigated brain microvascular CD3+ T cell burden in neuroPASC (24 mg/kg/day: *p* = 0.0073; 72 mg/kg/day: *p* = 0.0256). **F-I)** Representative Iba1 (red), CD68 (green) and DAPI (blue) immunostaining in the hippocampus of neuroPASC and mock infected mice treated with vehicle or 24 mg/kg/day of SAR502250 for 30 days. Heightened expression of the endosomal/lysosomal protein CD68 in Iba1+ microglia is associated with microglial reactivity. **J)** Quantification of hippocampal area Iba1. Two way ANOVA demonstrated significant effect of infection [F _(1, 21)_ = 80.41, *p* <0.0001] and infection*drug interaction [F _(3, 21)_ = 3.414, *p* =0.0362] on Iba1 immunoreactivity. Tukey’s test revealed that neuroPASC mice had significantly more hippocampal Iba1 than mock infected mice (*p* <0.0001). Tukey’s test further revealed that SAR502250 significantly mitigated hippocampal Iba1 area inneuroPASC (24 mg/kg/day: *p* = 0.0154; 72 mg/kg/day: *p* = 0.0518). **K)** Quantification of area of CD68 immunoreactivity within the Iba1+ microglial mask. Two way ANOVA demonstrated significant effect of infection [F _(1, 20)_ = 36.46, *p* <0.0001], drug treatment [F _(3, 20)_ = 8.119, *p*= 0.0010], and infection*drug interaction [F _(3, 20)_ = 3.733, *p* = 0.0280] on CD68+Iba1+ immunoreactivity. Tukey’s test revealed that neuroPASC significantly more hippocampal CD68+Iba1+ area (*p* <0.0001). Tukey’s test further revealed that SAR502250 significantly mitigated hippocampal CD68+Iba1+ area in neuroPASC (8 mg/kg/day: *p =* 0.0005; 24 mg/kg/day: *p* = 0.0054; 72 mg/kg/day: *p* = 0.0193). Scale bars are 200μm (A-D) and 50μm (F-I).

### GSK3 inhibition *reverses* long-term cognitive impairment and CNS lymphocyte infiltration after SARS-CoV-2_MA30_ infection

Next, we investigated if a “therapeutic” or “reversal” treatment regimen could reverse the neurological deficits caused by SARS-CoV-2_MA30_ infection. Animals were intranasally infected with 10^3^ FFU SARS-CoV-2_MA30_ as before. Disease was permitted to develop and progress for 23 days. We then initiated an 8-day treatment regiment of 8, 24 or 72 mg/kg/day of SAR502250 or vehicle administered once daily starting at 24 dpi, and continuing until euthanasia at 30 dpi (Figure 6A). Drug treatment did not impact body weight (Figure 6B).

**Figure 6.**
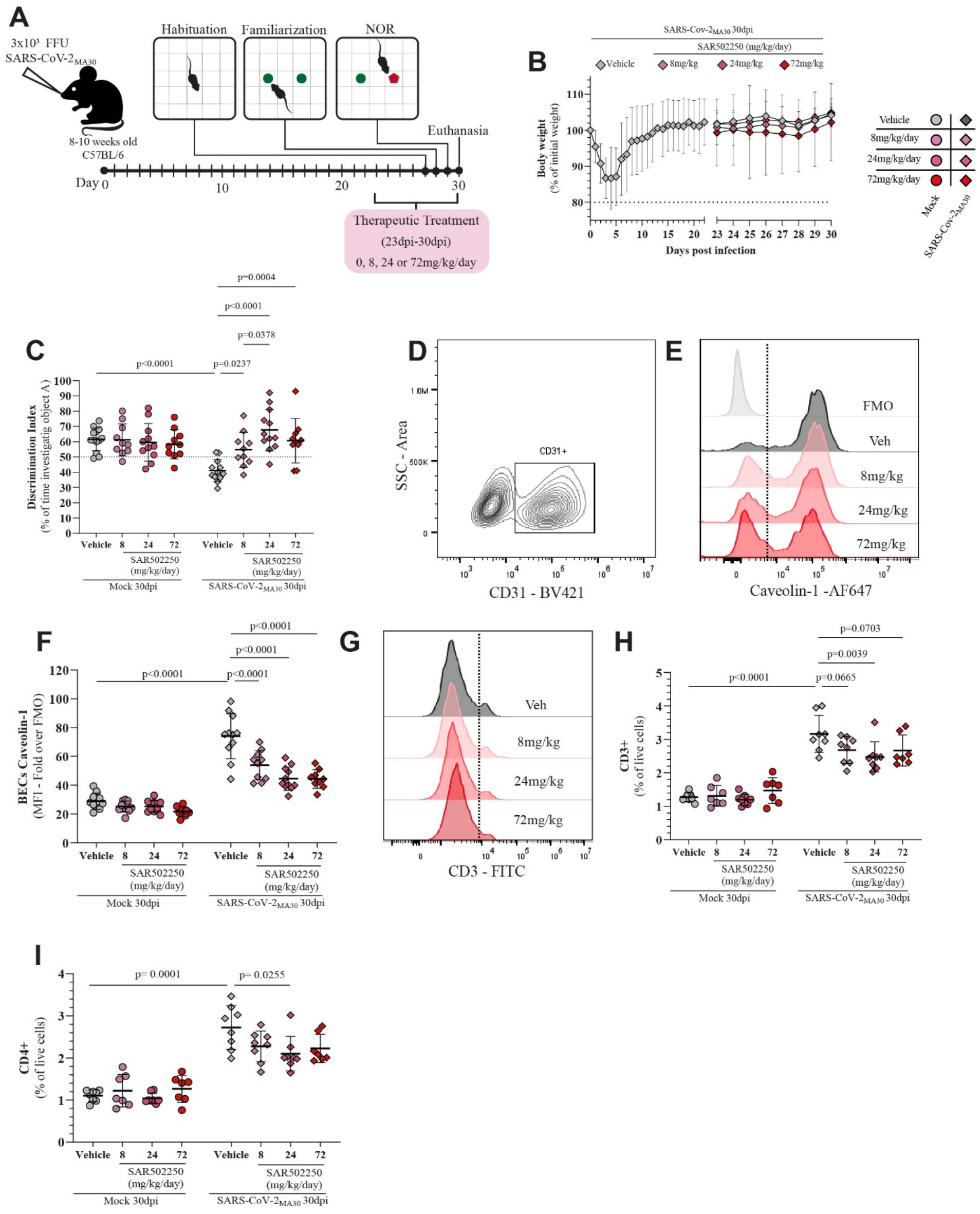
Therapeutic treatment with SAR502250 prevents memory impairment, neurovascular inflammation, and T cell burden in the brain in the MA30 neuroPASC mouse model. **A)** Eight to 10 week old C57BL/6 mice were intranasally infected with 10^3^ FFU OF SARS-CoV-2 MA30. Mice received 8, 24 or 72 mg/kg/day of SAR502250 or vehicle from 23 DPI to 30 DPI, which we refer to as the “therapeutic” neuroPASC dosage paradigm. Novel object recognition assay for learning/memory was conducted at 29 DPI and euthanasia at 30 DPI. **B)** Graph of body weight change. Two way ANOVA demonstrated a significant effect of infection [F _(1, 717)_ = 122.2, *p* <0.0001], DPI [F _(22, 717)_ = 10.02, *p* <0.0001], and infection*DPI interaction [F _(22, 717)_ = 5.979, *p* <0.0001]. Dunnet’s test revealed that infected mice had maximum weight loss at 2-5 DPI (*p* < 0.0001), moderate weight reduction from 6-7 DPI (*p* < 0.01), and recovery to baseline weight by 8 DPI. SAR502250 did not impact weight. **C)** In the novel object recognition, two way ANOVA revealed a significant effect of drug [F _(3, 80)_ = 5.191, *p* = 0.0025] and infection*drug interaction [F _(3, 80)_ = 7.606, *p* = 0.0002]. Tukey’s test revealed that neuroPASC mice were impaired (*p* <0.0001). All SAR502250 doses restored NOR discrimination in neuroPASC mice (8 mg/kg/day: *p* = 0.0237; 24 mg/kg/day: *p* <0.0001; 72 mg/kg/day: *p* = 0.0004). **D)** Flow cytometry of brain microvascular single cell suspension gated for CD31+ endothelial cells. **E-F)** Histogram and quantification of Cav-1 within CD31+ endothelial cells. FMO = fluorescence minus one negative control. Two way ANOVA revealed a significant effect of infection [F _(1, 74)_ = 251.0, *p* <0.0001], drug treatment [F _(3, 74)_ = 20.75, *p* <0.0001], and infection*drug interaction [F _(3, 74)_ = 20.75, *p* <0.0001]. Tukey’s test revealed that neuroPASC elevated brain endothelial cell Cav-1 (*p* <0.0001). All SAR502250 doses reduced brain endothelial Cav-1 in neuroPASC mice (8, 24, and 72mg/kg/day: *p* <0.0001). **G-H)** Histogram and quantification of CD3+ T cells in microvascular enriched brain fraction of neuroPASC and mock infected mice treated with vehicle or SAR502250. Two-way ANOVA demonstrated effect of infection [F _(1, 53)_ = 213.0, *p* <0.0001]. Tukey’s test revealed that neuroPASC increased brain microvascular CD3+ T cells (*p* <0.0001). SAR502250 mitigated brain microvascular CD3+ T cell burden in neuroPASC (24mg/kg/day: *p* = 0.0039)]. **I)** Quantification of CD4+ CD3+ T cells in microvascular enriched brain fraction of neuroPASC mice treated with vehicle or SAR502250. Two-way ANOVA demonstrated effect of infection [F _(1, 53)_ = 173.1, *p* <0.0001] and infection*drug treatment interaction [F _(3, 53)_ = 2.937, *p* = 0.0416]. Tukey’s test revealed that neuroPASC increased brain microvascular CD4+ T cells (*p* <0.0001). Tukey’s test further revealed that SAR502250 mitigated brain microvascular CD4+ T cell burden in neuroPASC mice (24 mg/kg/day: *p* = 0.0039; 72 mg/kg/day: *p* = 0.0368).

Importantly, 8-day “therapeutic” treatment with SAR502250 significantly reversed the learning/behavior deficits observed in the NOR assays at all doses studied (Figure 6C). Other neurobehavioral effects of the 8-day treatment with SAR502250 included variable reduction in voluntary locomotion in the open field (Supplementary Figure 6B-E).

We next sought to understand how the 8-day “therapeutic” treatment with SAR502250 impacted the neurovasculature and leukocyte infiltration. Infection-induced Caveolin-1 overexpression in brain endothelial cells drops in a dose dependent manner after 8 days of treatment (Figure 6D-F). Moreover, we were able to observe a reduction in neurovascular CD3^+^ and CD4^+^ lymphocytes after 8 days of treatment with 24 or 72 mg/kg/day of SAR502250 (Figure 6H-I). As before, we noted positive correlations between brain endothelial cell Caveolin-1 and T lymphocytes, and negative correlations between Caveolin-1, T cells, and memory in the novel object recognition assay (Supplementary Figure 6F-H). This is consistent with the notion that the actions of Caveolin-1 on brain endothelial cells are part of the mechanism involved in long-term neuroinflammation after COVID-19.

Next, we assessed the effect of 8-day “therapeutic” treatment with SAR502250 on brain content of the blood protein fibrinogen as an indicator of BBB permeability to blood macromolecules. Fibrinogen burden in the hippocampus of infected mice was significantly reversed by 24 and 72 mg/kg/day treatment regiments (Figure 7A-E). Furthermore, we noted dose dependent decrease in hippocampal Iba-1 immunoreactive area (Figure 7F-J), and 8-day treatment with all doses of SAR502250 reversed microglial reactivity.

**Figure 7.**
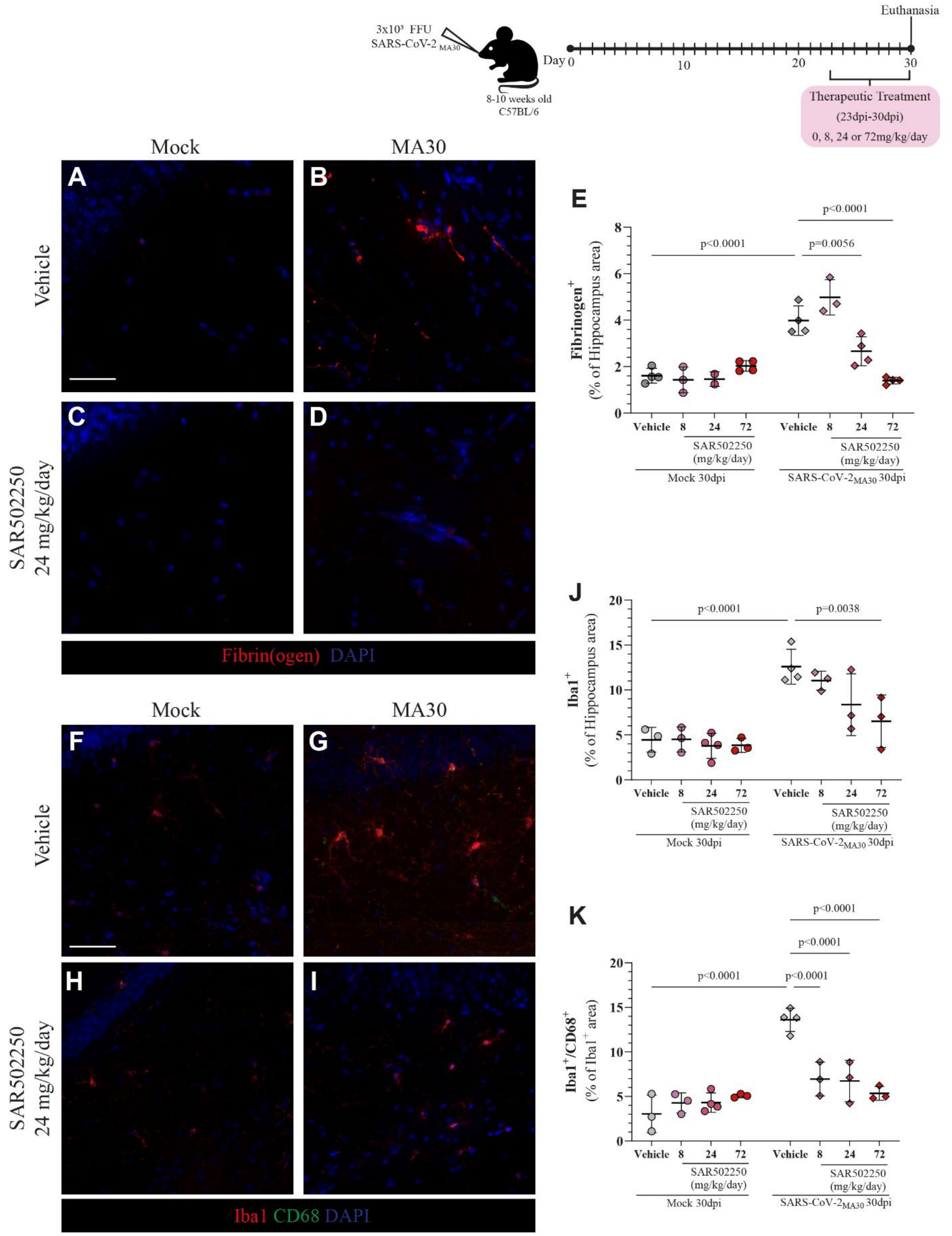
Therapeutic treatment with SAR502250 prevents fibrinogen accumulation and microglial activation in the MA30 neuroPASC mouse model. Eight to 10 week old C57BL/6 mice were intranasally infected with 10^3^ FFU OF SARS-CoV-2 MA30. Mice received 8, 24 or 72 mg/kg/day of SAR502250 or vehicle from 23 DPI to 30 DPI, which we refer to as the “therapeutic” neuroPASC dosage paradigm. Mice were euthanized at 30 DPI. **A-E)** Immunostaining and quantification for fibrinogen (red) and DAPI (blue) in the hippocampus of neuroPASC mice and mock infected controls treated with 0 (vehicle) or 24 mg/kg/day of SAR502250 for 8 days. Accumulation of the blood protein fibrinogen in the CNS suggests BBB permeability. Two-way ANOVA demonstrated significant effect of infection [F _(1, 20)_ = 72.75, *p*<0.0001], drug treatment [F _(3, 20)_ = 13.22, *p* <0.0001], and infection*drug interaction [F _(3, 20)_ = 23.68, *p*<0.0001]. Tukey’s multiple comparisons test revealed that neuroPASC increased hippocampal fibrinogen immunoreactive area in vehicle-treated mice (*p* <0.0001). Tukey’s test further revealed that SAR502250 mitigated brain microvascular CD3+ T cell burden in neuroPASC (24 mg/kg/day: *p* = 0.0056; 72 mg/kg/day: *p* <0.0001). **F-I)** Representative immunostaining and quantification of Iba1 (red), CD68 (green) and DAPI (blue) in the hippocampus of neuroPASC and mock infected mice treated with vehicle or 24 mg/kg/day of SAR502250 for 8 days. Heightened expression of the endosomal/lysosomal protein CD68 in Iba1+ microglia is associated with microglial reactivity. **J)** Quantification of hippocampus area immunoreactive for Iba1. Two way ANOVA demonstrated significant effect of infection [F _(1, 18)_ = 50.21, *p*<0.0001] and drug treatment [F _(3, 18)_ = 3.912, *p* = 0.0259]. Tukey’s multiple comparisons test revealed that neuroPASC increased hippocampal Iba1 area in vehicle treated mice (*p* <0.0001). Tukey’s test further revealed that SAR502250 mitigated high hippocampal Iba1 in neuroPASC (24 mg/kg/day: *p* = 0.0503; 72 mg/kg/day: *p* = 0.0038). **K)** Quantification of CD68 immunoreactive area within Iba1+ area. Two way ANOVA demonstrated significant effect of infection [F _(1, 18)_ = 46.41, *p* <0.0001], drug treatment [F _(3, 18)_ = 6.373, *p* = 0.0039], and infection*drug interaction [F _(3, 18)_ = 15.44, *p* <0.0001]. Tukey’s test revealed that neuroPASC increased hippocampal CD68+Iba1+ area in mice treated with vehicle (*p* <0.0001). Tukey’s test further revealed that SAR502250 significantly mitigated hippocampal CD68+Iba1+ in neuroPASC mice (8, 24, and 72 mg/kg/day: *p* <0.0001). Scale bars are 200 μm (A-D) and 50 μm (F-I).

The Wnt/beta-catenin signaling pathway in brain endothelial cells influences aspects of BBB including Caveolin-1 transcytosis, fibrinogen influx, and leukocyte infiltration. We next sought to determine the effects of 8-day “therapeutic” treatment with SAR502250 on brain endothelial cell beta-catenin levels at 30dpi. Using an immunostaining approach, we measured total beta-catenin (Figure 8A-E) and vascular beta-catenin (Figure 8F-J) in the hippocampus. We found that total beta-catenin (Figure 8E) and endothelial beta-catenin (Figure 8J) were suppressed at 30dpi and significantly restored to mock-infected levels by 8-day “therapeutic” treatment with SAR502250. Vascular area was unchanged (Figure 8K). Similarly, in cultured primary brain endothelial cells, SAR502250 induced a temporally regulated elevation in beta-catenin (Figure 8L-M).

**Figure 8.**
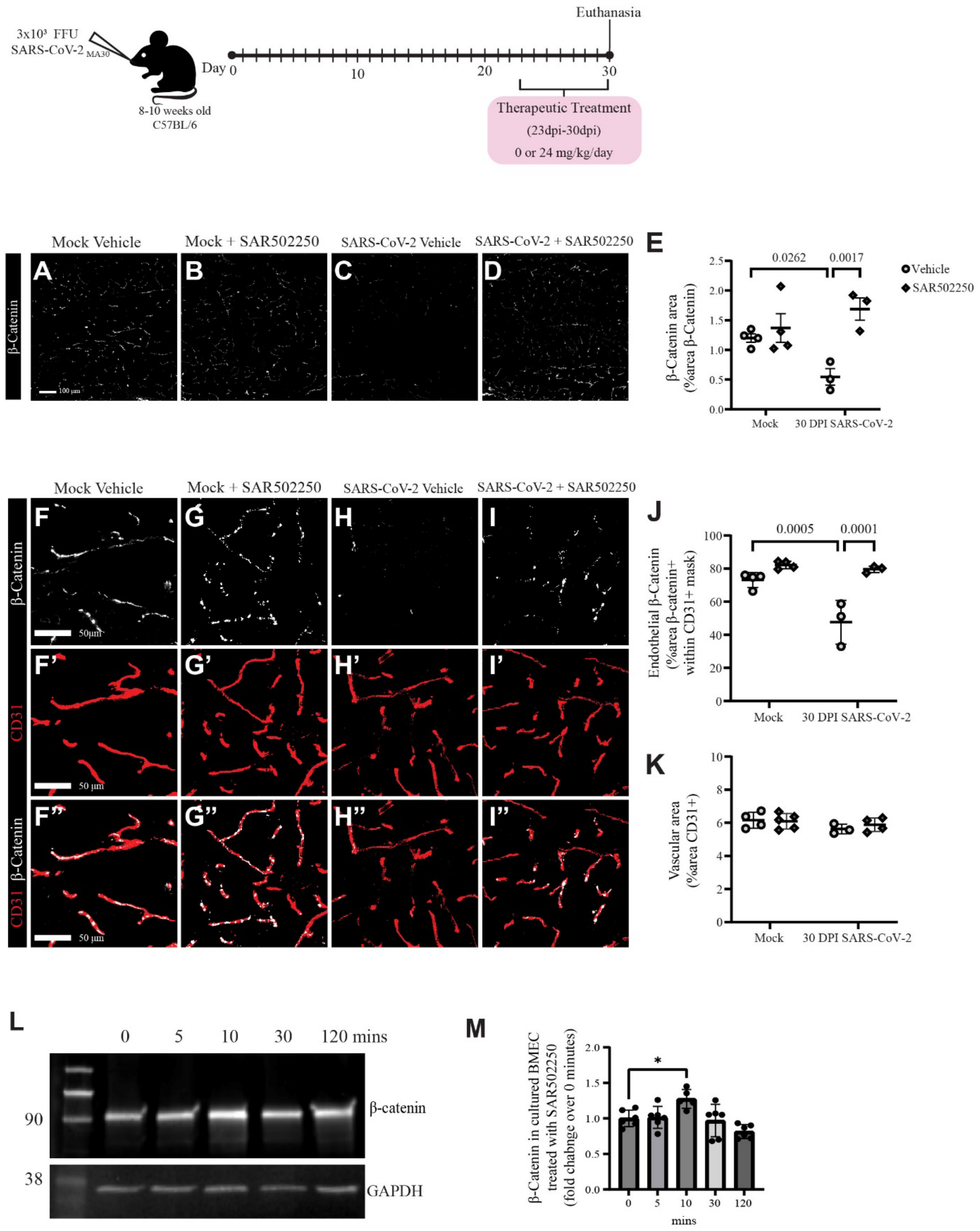
Therapeutic treatment with SAR502250 restores brain endothelial cell beta-catenin in the MA30 neuroPASC mouse model. **A-K)** Eight to 10 week old C57BL/6 mice were intranasally infected with 10^3^ FFU OF SARS-CoV-2 MA30 or saline (mock). Mice received 24 mg/kg/day of SAR502250 (or vehicle) from 23 DPI to 30 DPI, which we refer to as the “therapeutic” neuroPASC dosage paradigm. Mice were euthanized at 30 DPI. **A-D)** Immunostaining for the GSK3 target beta-catenin (white) in the hippocampus of neuroPASC or mock infected mice treated with SAR502250 or vehicle. **E)** Quantification of hippocampus area immunopositive for beta-catenin. Two-way ANOVA demonstrated significant effect of drug [F _(1, 10)_ = 13.60, *p* = 0.0042] and drug*infection interaction [F _(1, 10)_ = 7.502, *p* = 0.0209]. Fisher’s LSD test revealed significant suppression of hippocampal beta-catenin in neuroPASC vehicle treated mice (*p =* 0.0262), which was significantly corrected by SAR502250 (*p* = 0.0017). **F-I”)** Co-immunostaining for the GSK3 target beta-catenin and the endothelial cell marker CD31 in the hippocampus of mice in neuroPASC or mock infected mice treated with SAR502250 or vehicle. **F-I)** are single channel images for beta-catenin (white); **F’-I’)** are single channel images for CD31 (red), and **F”-I”**) are overlays of beta-catenin (white) and CD31 (red). **J)** Quantification of endothelial area immunoreactive for beta-catenin. Two-way ANOVA demonstrated significant effect of drug [F _(1, 10)_ = 33.24, *p* = 0.0002], infection [F _(1, 10)_ = 15.57, *p* = 0.0028], and drug*infection interaction [F _(1, 10)_ = 10.33, *p* = 0.0093]. Fisher’s LSD test revealed significant suppression of endothelial beta-catenin in neuroPASC vehicle treated mice (*p =* 0.0005), which was significantly corrected by SAR502250 (*p* = 0.0001). **K)** Vascular area (% CD31+) was unchanged by drug or infection. **L-M)** Beta-catenin levels were assessed in cultured primary mouse brain endothelial cells treated with 100 µM SAR502250 for 0 (vehicle), 5, 10, 30, or 120 minutes. One-way ANOVA demonstrated significant effect of drug [F _(4, 24)_ = 6.176, *p* = 0.0015]. Dunnett’s multiple comparisons test revealed significantly increased beta-catenin with 10 minutes SAR502250 (*p* = 0.0247).

Altogether this data shows that BBB permeability is a persistent feature of neuroPASC in the SARS-CoV-2 MA30 mouse model, and that pharmacologic GSK3 inhibition can prevent or reverse the chronic BBB permeability, neuroinflammation, and memory impairment caused by SARS-CoV-2 infection.

## Discussion

What causes the neurological sequelae of SARS-CoV-2? In 2026, half a decade after the start of the pandemic, between 5% and 30% of people worldwide have ongoing neurological post-acute sequalae of COVID-19 (neuroPASC) ^1,4,8–10^. It is unclear why some people experience(d) neurological sequalae of this respiratory infection, and it is fundamentally unclear why so many people have failed to recover. Previous work has correlated radiological evidence of BBB permeability with clinically significant cognitive deficits in patients experiencing neuroPASC, suggesting that ongoing BBB dysregulation may contribute ^54^. Important questions remain about the mechanisms of BBB dysregulation and it’s potential role in post-infectious neurological disease. We have used a preclinical animal model to begin to address the mechanisms of vulnerability to, and recovery from, neurological sequalae of respiratory infection by focusing on key cell biological pathways known to regulate BBB function.

In the present study, we report that BBB permeability and deficits of learning and memory persist for two months after SARS-CoV-2 MA30 respiratory infection. Thus, blood-borne fibrinogen and CD4+ T leukocytes were significantly elevated in the brain at 60 days post infection. BBB leakage correlated with neuroinflammation. Concordantly, BBB leakage and neuroinflammation correlated with cognitive impairment in our mouse model, as has been reported in neuroPASC patients. Our work is consistent with prior findings that transient respiratory infection causes neuroinflammation and neurological impairment in COVID-19/neuroPASC animal models ^24,83,92–94^.

Moreover, we show that a small molecule inhibitor of glycogen synthase kinase 3 is able to mitigate signs of cognitive impairment, neuroinflammation, and BBB deficiency, even when drug treatment is initiated after neuroinflammation and neurologic disability are entrenched. Of mechanistic importance, neurobehavioral improvement after drug treatment correlated with restoration of key aspects of BBB homeostasis, including restricted CNS influx of blood proteins and cells. We were able to show that brain endothelial cell beta-catenin pathway activity is suppressed in neuroPASC, and is restored by SAR502250. Likewise, we were able to show that brain endothelial cell expression of Caveolin-1 was heightened in neuroPASC and attenuated with SAR502250. Low beta-catenin and high Caveolin-1 contributes to BBB vesicular trafficking and tight junction remodeling in neuroinflammatory states including acute SARS-CoV-2 infection^52,53,56,62,65,95–97^. Our work is therefore consistent with a role for persistent BBB dysfunction in the presentation of neuroPASC. This supports the concept that strategies that improve BBB function represent potential therapeutic interventional strategies for neuroPASC. Future studies will be required to test the causality of specific structural and functional BBB deficits such as caveolar transcytosis in the neuroPASC mouse model.

In conclusion, our work joins a larger body of work supporting that transient respiratory infection contributes to long-lasting neurological deficits, and advances the field by establishing targeting the GSK3 pathway as a potential therapeutic interventional target for reversing post-infectious BBB damage and neuropathology.

### Limitations

Although several studies evidence a higher mortality and severity of COVID-19 in males than females ^1,98^, and there are reports of increased incidence of neuroPASC in female patients^1,99,100^ ^1,99^ ^100^, we found no sex differences in SARS-CoV-2 MA30 induced neurobehavioral or neuropathological features in our study. This differs from other preclinical models of neuroPASC in which biological sex is a main factor^24^. This could indicate that biological sex has a relatively less critical contribution to BBB damage, neuroinflammation, and learning/memory deficits in this particular animal model. It is also important to acknowledge that our study has not examined the potential interaction of biological sex with chronological age, comorbidities, severity of infection, or repeated infection on the response to SARS-CoV-2 infection. Mechanistically, our study has not addressed the neural correlates of cognition. Potential mechanisms which are are not tested in the present study include that fibrinogen and leukocyte/monocyte/microglial derived cytokines impinge on synaptic stability and neural circuitry directly or through intermediate effects on a shifting neural milieu ^50,93,94^. Likewise, in the present study we have not identified the relative contributions of the multiple signal transduction pathways that GSK3 regulates in neuroPASC. It is likely that SAR50225 mediates protection through a multi-faceted regulation of pathways including beta-catenin and the BBB^56,58,101–105^.

## Supporting information

ARRIVE Reporting Guidelines

Statistical Report

Raw data

## Acknowledgments

This work was supported by the United States NIH 1R01NS135072 and 1RF1NS138437 to SEL and the Brazilian National Council for Scientific and Technological Development CNPq/MCTI/FNDCT #409051/2022-5 to RMG. SAR502250 was provided by Sanofi.

