## Supplementary Figures for "Pharmacological GSK3 inhibition reverses BBB permeability and neurological post-acute sequalae of COVID-19 in mice"

**Affiliations:** [1]Department of Anatomy and Cell Biology, University of Illinois at Chicago, College of Medicine, Chicago, IL 60612, USA. [2] Laboratory of Immunopharmacology, Oswaldo Cruz Institute, FIOCRUZ, Rio de Janeiro, Brazil; [3] Program in Immunology and Inflammation, Federal University of Rio de Janeiro(UFRJ), Brazil; [4]Department of Biochemistry and Molecular Biology, University of Illinois at Chicago, College of Medicine, Chicago, IL 60612, USA; [5] Rare & Neurological Diseases, Sanofi, Cambridge, MA, 02141, USA, [6]Department of Microbiology and Immunology, University of Illinois at Chicago, College of Medicine, Chicago, IL 60612, USA.

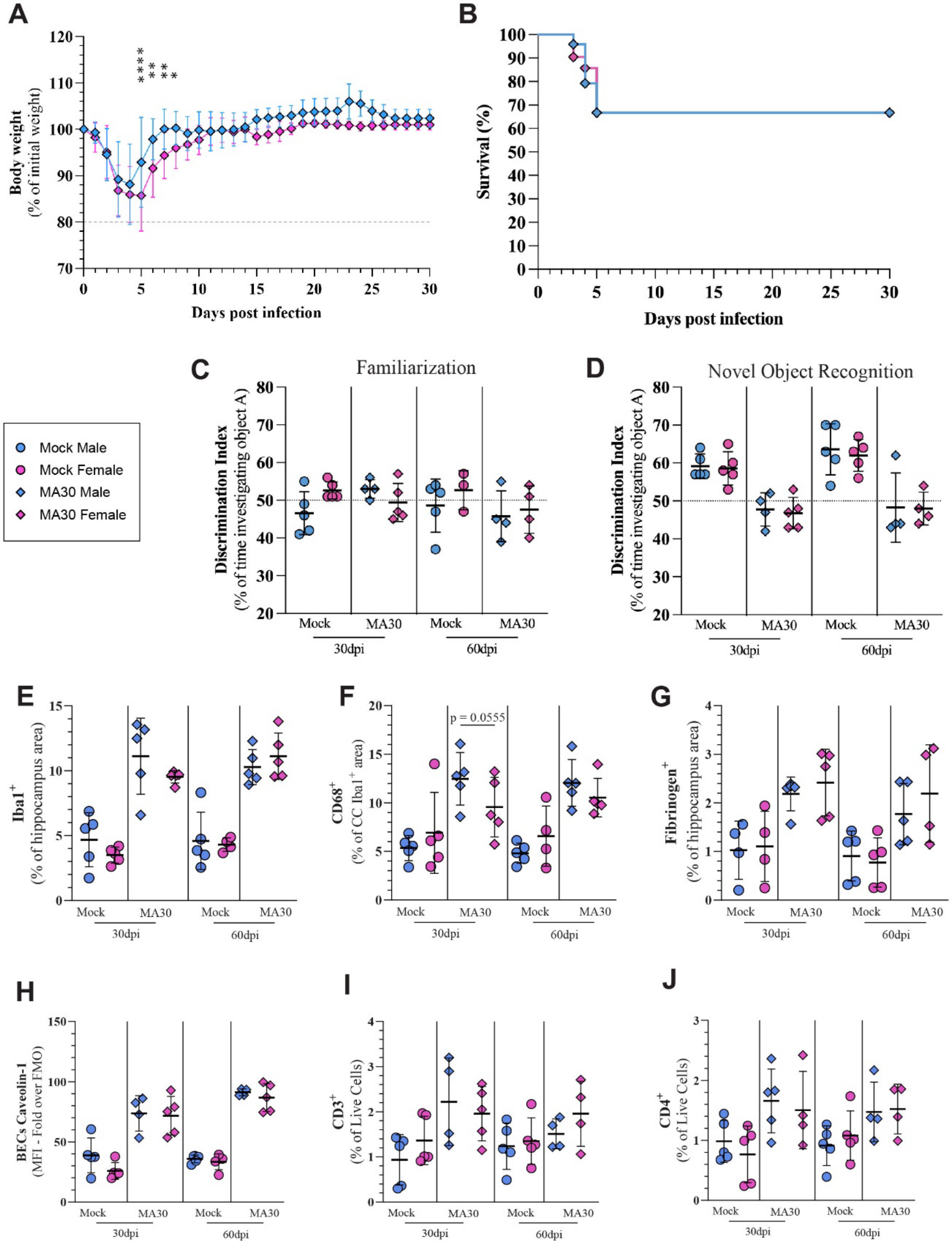


Supplementary Figure 1

**Supplementary Figure 1. Neurological features of disease are similar in males and females in the MA30 neuroPASC mouse model. A)** Weight loss over time in MA30 infected male (blue) and female (red) mice. Two-way ANOVA demonstrated significant effect of days post infection (DPI) [$F_{(30, 439)} = 20.31$, $p < 0.0001$] and sex [$F_{(1, 439)} = 30.25$, $p < 0.0001$] on weight loss in infected mice. Sidak’s multiple comparisons test revealed that female mice had more severe weight loss than male mice at 5 DPI ($p < 0.0001$), 6-7 DPI ($p < 0.01$), and 8 DPI ($p < 0.05$). **B)** **N**o significant differences between males and females in survival by Log-rank Mantel-Cox test. **C)** No significant difference between males and females in familiarization in the novel object recognition task as assessed by two-way ANOVA and Fisher’s LSD multiple comparisons test. **D)** No significant difference between males and females in novel object recognition discrimination index as assessed by two-way ANOVA followed by Fisher’s LSD multiple comparisons test. **E)** No significant difference between males and females in Iba1 immunoreactivity as assessed by two-way ANOVA and Fisher’s LSD. **F)** No significant difference between males and females in CD68/Iba1 immunoreactivity as assessed by two-way ANOVA and Fisher’s LSD. However, a non significant trend towards more CD68/Iba1 immunoreactivity was observed in infected males as compared to infected females ($p = 0.0555$). **G)** No significant difference between males and females in fibrinogen+ area as assessed by two-way ANOVA and Fisher’s LSD. **H)** No significant difference between males and females in brain endothelial cell Caveolin-1 as assessed by two-way ANOVA and Fisher’s LSD. **I)** No significant difference between males and females in CD3+ T cells associated with brain microvasculature as assessed by two-way ANOVA and Fisher’s LSD. **J)** No significant difference between males and females in CD4+CD3+ T cells associated with brain microvasculature as assessed by two-way ANOVA and Fisher’s LSD.

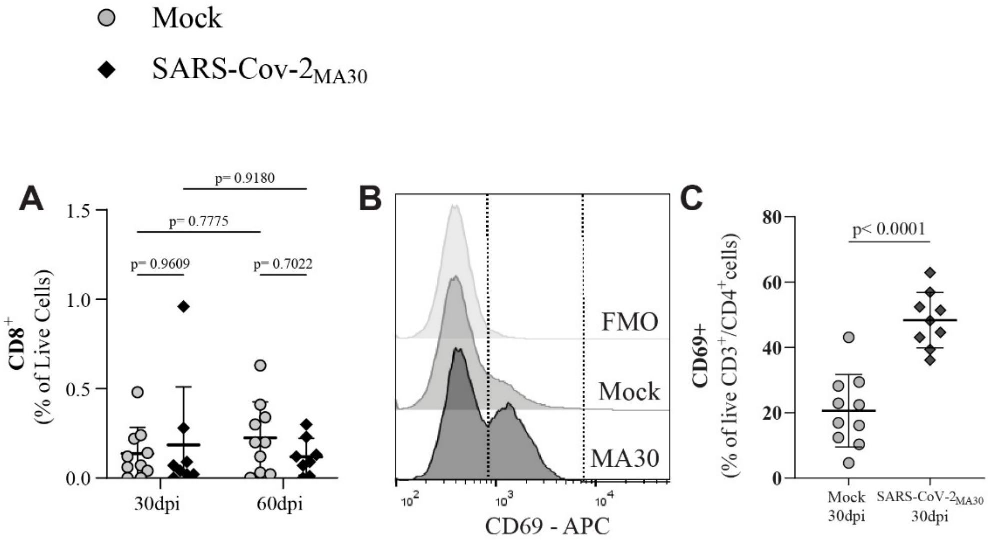


**Supplementary Figure 2. CD4 T cell activation marker expression in brains in the MA30 neuroPASC mouse model.** Brain microvascular enriched fractions were prepared for flow cytometry from brains of MA30 infected 30 DPI and mock infected mice, as in Figure 2. Single cell suspensions gated for live single CD3+. **A)** Percent of CD3+ CD8+ T cells in CNS is not different as assessed by two way ANOVA. B**)** Histogram demonstrating expression of the early activation marker CD69 in CD3+CD4+ T cells. FMO = fluorescence minus one negative control. **C)** Percent of CD3+CD4+ T cells expressing CD69 is significantly greater in from SARS-CoV-2 30 DPI mice as compared to mock infected mice as assessed by unpaired T test ($p < 0.0001$).

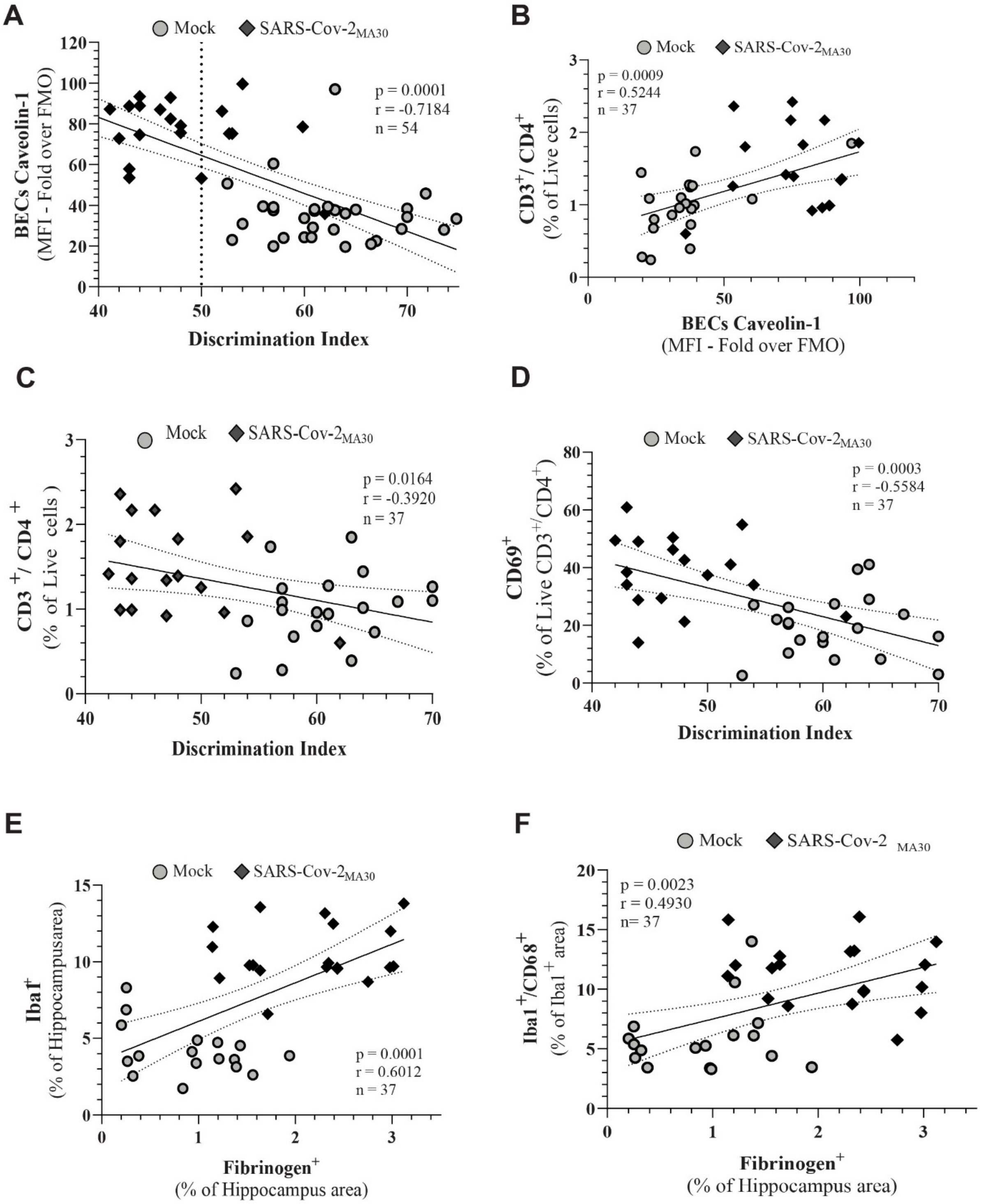


Supplementary Figure 3

**Supplementary Figure 3. Correlations between neuropathological features and deficits of learning and memory in the SARS-CoV-2 MA30 neuroPASC mouse model.** Pearson’s test for strength of correlations between two factors was conducted on mice from mock infected (light gray) and SARS-CoV-2 MA30 30DPI (dark gray) groups. **A)** Significant negative correlation between brain endothelial cell Caveolin-1 expression and discrimination index on the novel object recognition assay of learning and memory ($p = 0.0001$). **B)** Significant correlation between brain endothelial cell Caveolin-1 expression and frequency of CD4+CD3+ T cells in brain ($p = 0.0009$). **C)** Significant negative correlation between frequency of CD4+CD3+ T cells in brain and discrimination index on the novel object recognition assay of learning and memory ($p = 0.0164$). **D)** Significant negative correlation between frequency of CD69+CD4+CD3+ T cells in brain and discrimination index on the novel object recognition assay of learning and memory ($p = 0.0003$). **E)** Significant correlation between hippocampal area immunoreactivity for Iba1 and fibrinogen ($p = 0.0001$). **F)** Significant correlation between hippocampal area immunoreactivity for CD68/Iba1 an fibrinogen ($p = 0.0023$).

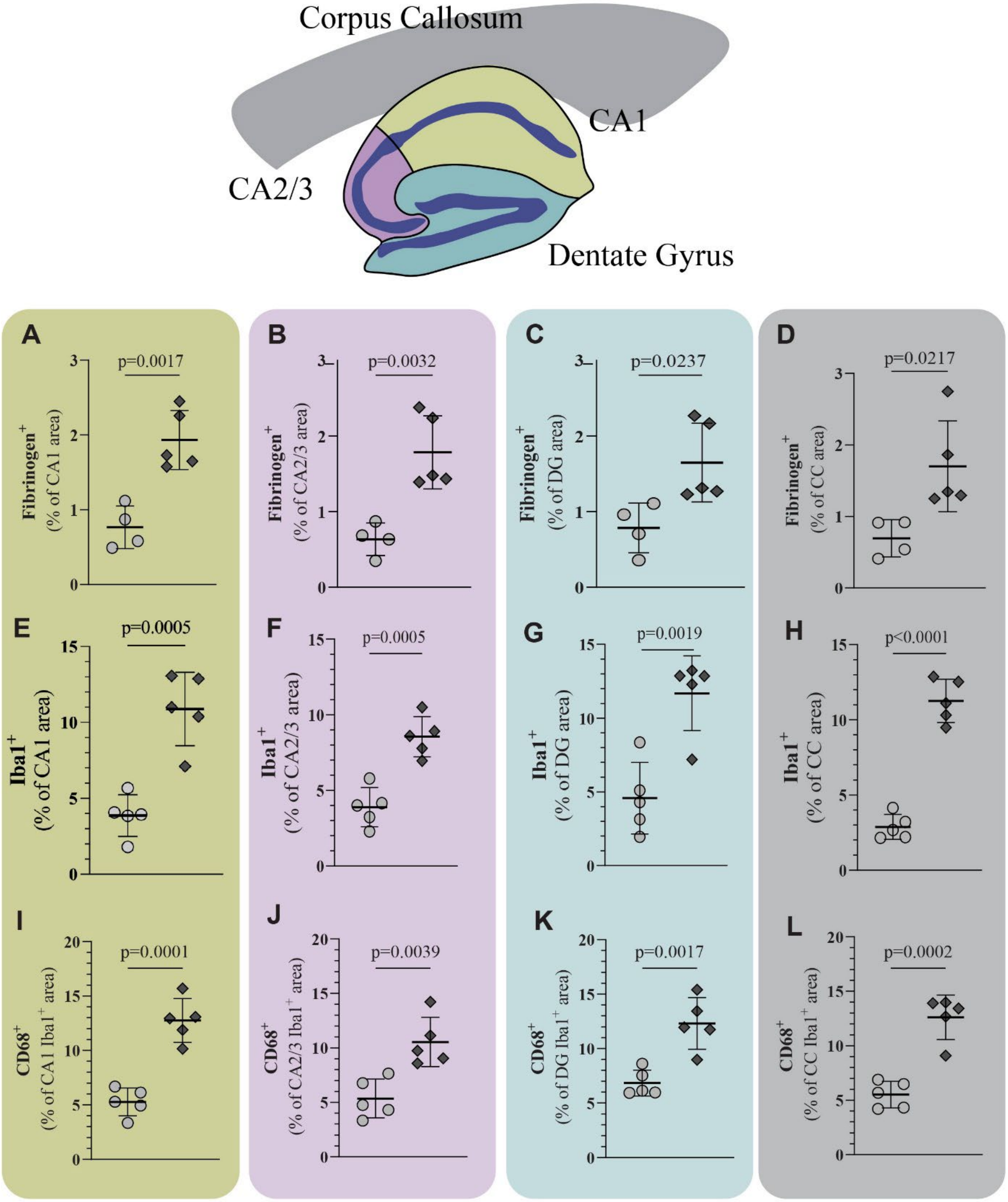


Supplementary Figure 4

**Supplementary Figure 4. Similar neuropathologic features of the neuroPASC model observed across neuroanatomic subregions of the hippocampus and the corpus callosum.** Comparisons were made between MA30 30 DPI and mock infected mice, using unpaired t-test. **A-D)** Quantification of fibrinogen immunostaining in Hippocampus CA1 (A; $p = 0.0017$), CA2/3 (B; $p = 0.0032$), Dentate Gyrus (C; $p = 0.0237$) and Corpus Callosum (D; $p = 0.0217$). **E-H)** Quantification of Iba1 staining in Hippocampus CA1 (E; $p = 0.0005$), CA2/3 (F; $p = 0.0005$), Dentate Gyrus (G; $p = 0.0019$) and Corpus Callosum (H; $p < 0.0001$). **I-L)** Quantification of the colocalization of Iba1 and CD68 in Hippocampus CA1 (I; $p = 0.0001$), CA2/3 (J; $p = 0.0039$), Dentate Gyrus (K; $p = 0.0017$) and Corpus Callosum (L; $p = 0.0002$).

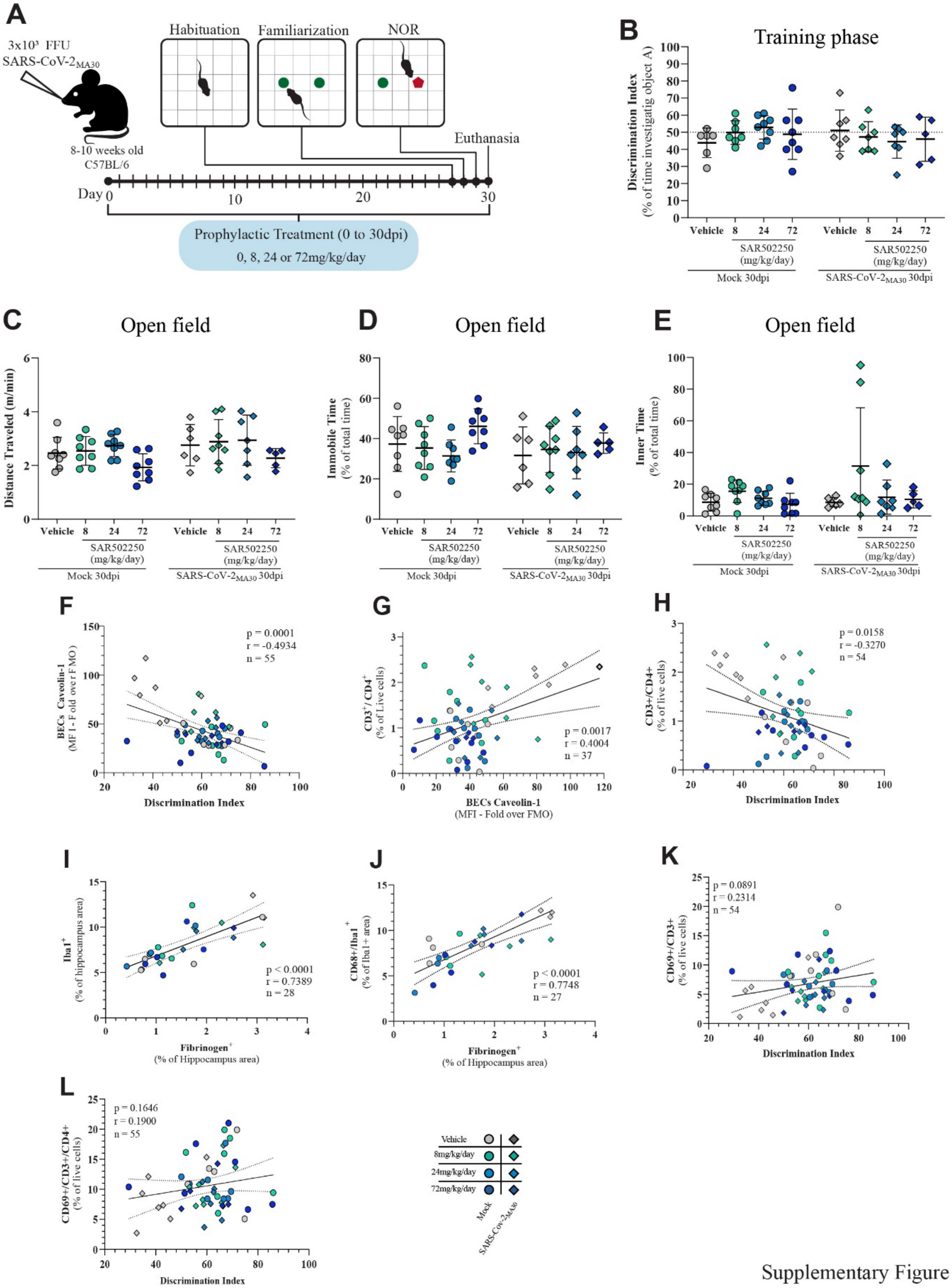


Supplementary Figure 5

**Supplementary Figure 5. Supplementary data related to neurobehavior and neuropathology in experiments in which mock and MA30 infected mice were treated prophylactically with SAR502250.** **A)** Schematic. 8-10 week old male C57/Bl6 mice were intranasally inoculated with SARS-CoV-2 MA30 or saline (mock). Mice were treated daily, beginning on the day of SARS-CoV-2 infection, with vehicle (0 mg/kg/day) or low/medium/high dose SAR502250 (8 mg/kg/day, 24 mg/kg/day, or 72 mg/kg/day). Neurobehavioral testing was conducted between 27 DPI and 29 DPI. Euthanasia was at 30 DPI. **B)** Two-way ANOVA demonstrated that there were no significant differences between groups in the familiarization task. **C)** Two-way ANOVA demonstrated a significant effect of drug [$F_{(3, 50)} = 3.333$, $p = 0.0267$] on distance traveled in the open field, but no pairwise comparisons achieved significance. There was a non-significant trend towards less voluntary locomotion ($p = 0.0694$) for mock infected treated with vehicle compared with mock infected receiving 72 mg/kg/day. **D)** Immobile time in the open field was not significantly different between groups by two way ANOVA. **E)** Two way ANOVA demonstrated a significant effect of drug on time spent in the inner region of the open field arena [$F_{(3, 50)} = 3.293$, $p = 0.0279$]. Tukey’s multiple comparisons test revealed this was driven by a significant increase in inner time in the infected 8 mg/kg/day group versus infected vehicle treated group ($p = 0.0348$). **F)** Pearson’s test revealed a significant inverse correlation between brain endothelial cell Caveolin-1 expression and performance on the novel object recognition task ($p = 0.0001$). **G)** Pearson’s test revealed a significant inverse correlation between brain endothelial cell Caveolin-1 expression and CD4+/CD3+ T cell frequency in brain ($p = 0.0017$). **H)** Pearson’s test revealed a significant inverse correlation between CD4+/CD3+ T cell frequency in brain and performance on the novel object recognition task ($p = 0.0158$). **I)** Pearson’s test revealed a significant correlation between hippocampal area positive for immunostainings for Iba1 and Fibrinogen ($p < 0.0001$). **J)** Pearson’s test revealed a significant correlation between CD68+/Iba1+ area and Fibrinogen ($p < 0.0001$). **K)** Pearson’s test revealed no significant inverse correlation between CD69+CD3+ T cell frequency in brain and performance on the novel object recognition task in the prophylactic drug treatment study ($p = 0.0158$). **L)** Pearson’s test revealed no significant inverse correlation between CD69+CD4+CD3+ T cell frequency in brain and performance on the novel object recognition task in the prophylactic drug treatment study ($p = 0.1646$).

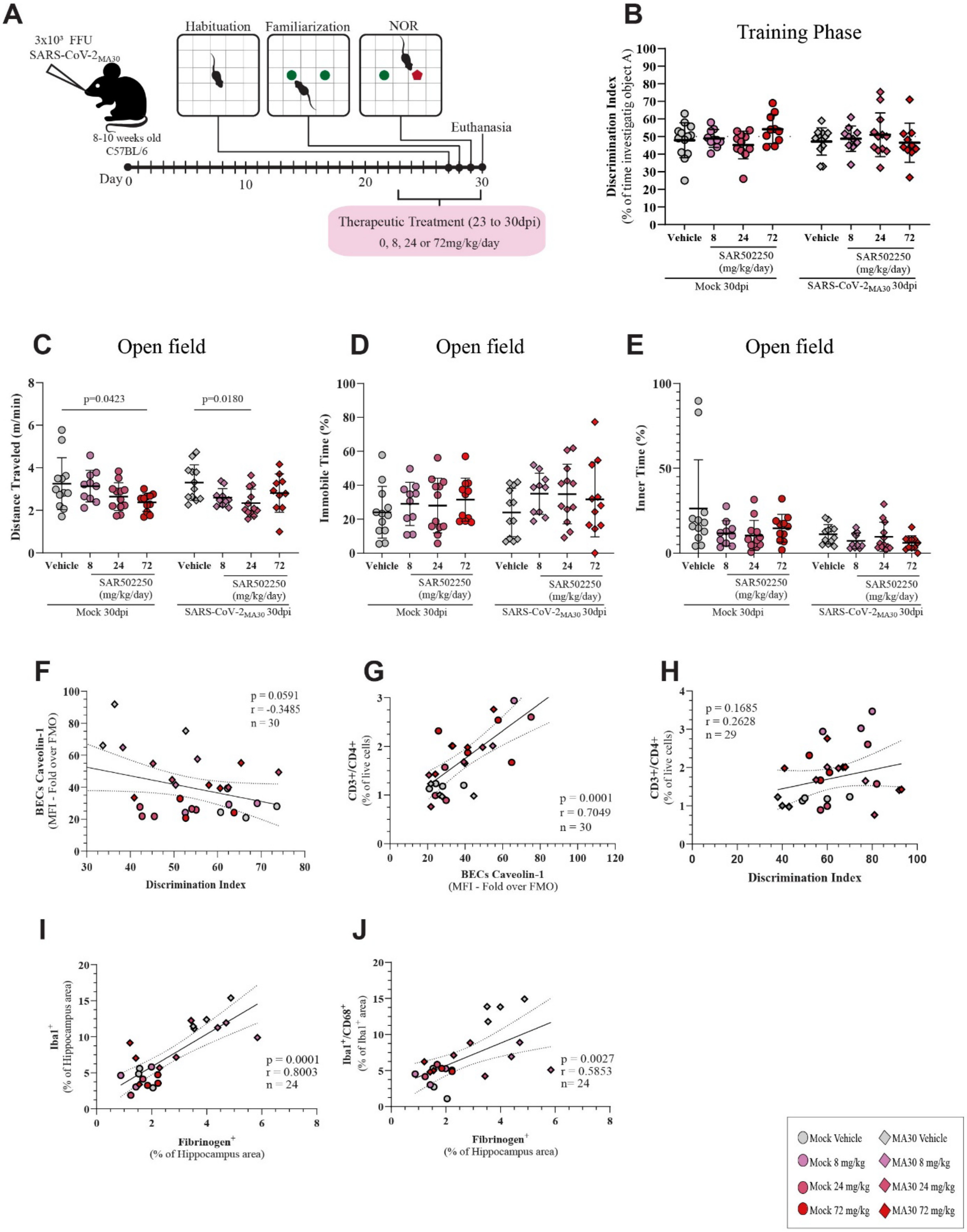


Supplementary Figure 6

**Supplementary Figure 6. Supplementary data related to neurobehavior and neuropathology in experiments in which mock and MA30 infected mice were treated with SAR502250 after establishment of disease. A)** Schematic. 8-10 week old male C57/Bl6 mice were intranasally inoculated with SARS-CoV-2 MA30 or saline (mock). Mice were treated daily, beginning on 23 DPI, with vehicle (0 mg/kg/day) or low/medium/high dose SAR502250 (8 mg/kg/day, 24 mg/kg/day, or 72 mg/kg/day). Neurobehavioral testing was conducted between 27 DPI and 29 DPI. Euthanasia was at 30 DPI. **B)** Two-way ANOVA demonstrated that there were no significant differences between groups in the familiarization task. **C)** Two-way ANOVA demonstrated a significant effect of drug [$F_{(3, 81)} = 4.731$, $p = 0.0043$] on distance traveled in the open field. Tukey’s multiple comparisons test revealed that mock infected mice receiving 72 mg/kg/day traveled less than those receiving vehicle ($p = 0.0423$). MA30 infected mice receiving 24 mg/kg/day traveled less than those receiving vehicle ($p = 0.018$). **D)** Immobile time in the open field was not significantly different between groups by two way ANOVA. **E)** Two way ANOVA demonstrated a significant effect of drug [$F_{(3, 82)} = 2.944$, $p = 0.0377$] and infection [$F_{(1, 82)} = 7.628$, $p = 0.0071$] on time spent in the inner region of the open field arena. Tukey’s multiple comparisons test revealed there was significantly less inner time in vehicle-treated MA30 mice as compared to vehicle-treated mock infected mice ($p = 0.0037$). As compared to vehicle-treated mock infected mice, there was significantly less inner time in mock infected mice treated with 8 mg/kg/day ($p = 0.036$) or with 24 mg/kg/day ($p = 0.0126$). **F)** Pearson’s test revealed a non-significant inverse correlation between brain endothelial cell Caveolin-1 expression and performance on the novel object recognition task ($p = 0.0591$). **G)** Pearson’s test revealed a significant inverse correlation between brain endothelial cell Caveolin-1 expression and CD4+/CD3+ T cell frequency in brain ($p = 0.0001$). **H)** Pearson’s test revealed no significant correlation between CD4+/CD3+ T cell frequency in brain and performance on the novel object recognition task ($p = 0.1685$). **I)** Pearson’s test revealed a significant correlation between hippocampal area positive for immunostainings for Iba1 and Fibrinogen ($p = 0.0001$). **J)** Pearson’s test revealed a significant correlation between CD68+/Iba1+ area and Fibrinogen ($p = 0.0001$).
