## Supplementary material for "Pharmacological GSK3 inhibition reverses BBB permeability and neurological post-acute sequalae of COVID-19 in mice": Raw data

| Mouse characteristics | | | | | | | | | | Behavior | | | | | Flow cytometry of the dissociated brain microvasculature | | | | | | Iba1+ Area | CD68+Iba1+ | Fibrinogen+ |
|---|---|---|---|---|---|---|---|---|---|---|---|---|---|---|---|---|---|---|---|---|---|---|---|
| Cohort | # | Mouse Code | Age (Weeks) | Genotype | Sex | Infection (Mock vs MA30) | DPI at euthanasia | Drug dosage | Treatment regimen | Open Field - Distance traveled (m/min) | Open Field - Imobile time (%) | Open Field - inner region time (%) | Object Familiarization (% preference object A) | NOR - (% preference novel object) | CD3+ (% of live cells) | CD3+/CD69 (Fold over FMO) | CD3+/CD4+ (% of live cells) | CD3+/CD4+/CD69 (Fold over FMO) | CD3+/CD8+ (% of live cells) | Caveolin-1 (Fold over FMO for CD31+ live singlets) | Hc(avg) | HC(avg) | HC(avg) |
| MA30 Cohot A (30dpi) | 1 | LM1 | 12 | C57Bl/6 | Male | Mock | 30 | - | - | | | | | | | | | | | | 5.553 | 5.553 | |
| | 2 | LM2 | 12 | C57Bl/6 | Male | Mock | 30 | - | - | | | | | | | | | | | | 5.8655 | 5.8655 | 0.204 |
| | 3 | LM3 | 12 | C57Bl/6 | Male | Mock | 30 | - | - | | | | | | | | | | | | 3.379 | 3.379 | 0.9745 |
| | 4 | LM4 | 12 | C57Bl/6 | Male | Mock | 30 | - | - | | | | | | | | | | | | 1.73 | 5.081 | 0.8375 |
| | 5 | LM5 | 12 | C57Bl/6 | Male | Mock | 30 | - | - | | | | | | | | | | | | 4.093 | 6.873 | 0.252 |
| | 6 | LM6 | 12 | C57Bl/6 | Female | Mock | 30 | - | - | | | | | | | | | | | | 4.187 | 6.598 | |
| | 7 | LM7 | 12 | C57Bl/6 | Female | Mock | 30 | - | - | | | | | | | | | | | | 2.6195 | 4.4025 | 1.5679 |
| | 8 | LM8 | 12 | C57Bl/6 | Female | Mock | 30 | - | - | | | | | | | | | | | | 3.623 | 14.0035 | 1.373 |
| | 9 | LM9 | 12 | C57Bl/6 | Female | Mock | 30 | - | - | | | | | | | | | | | | 3.144 | 6.017 | 1.399 |
| | 10 | LM10 | 12 | C57Bl/6 | Female | Mock | 30 | - | - | | | | | | | | | | | | 3.8695 | 3.451 | 1.945 |
| | 11 | LM11 | 12 | C57Bl/6 | Male | MA30 (3000 FFU | 30 | - | - | | | | | | | | | | | | 13.1655 | 13.1605 | 2.305 |
| | 12 | LM12 | 12 | C57Bl/6 | Male | MA30 (3000 FFU | 30 | - | - | | | | | | | | | | | | 12.4845 | 16.0715 | 2.39 |
| | 13 | LM13 | 12 | C57Bl/6 | Male | MA30 (3000 FFU | 30 | - | - | | | | | | | | | | | | 9.7875 | 11.77 | 1.56333 |
| | 14 | LM14 | 12 | C57Bl/6 | Male | MA30 (3000 FFU | 30 | - | - | | | | | | | | | | | | 13.563 | 12.77 | 1.635461 |
| | 15 | LM15 | 12 | C57Bl/6 | Male | MA30 (3000 FFU | 30 | - | - | | | | | | | | | | | | 6.588 | 8.588 | 1.71489 |
| | 16 | LM16 | 12 | C57Bl/6 | Female | MA30 (3000 FFU | 30 | - | - | | | | | | | | | | | | 9.922333 | 13.219 | 2.71489 |
| | 17 | LM17 | 12 | C57Bl/6 | Female | MA30 (3000 FFU | 30 | - | - | | | | | | | | | | | | 9.655 | 8.754 | 2.343 |
| | 18 | LM18 | 12 | C57Bl/6 | Female | MA30 (3000 FFU | 30 | - | - | | | | | | | | | | | | 9.631 | 8.0245 | 2.97 |
| | 19 | LM19 | 12 | C57Bl/6 | Female | MA30 (3000 FFU | 30 | - | - | | | | | | | | | | | | 9.702667 | 12.061 | 3.012 |
| | 20 | LM20 | 12 | C57Bl/6 | Female | MA30 (3000 FFU | 30 | - | - | | | | | | | | | | | | 8.699333 | 5.736 | 2.75 |
| MA30 Cohot B (60dpi) | 21 | LM21 | 12 | C57Bl/6 | Male | Mock | 60 | - | - | | | | | | | | | | | | 8.31 | 5.3815 | 0.254333 |
| | 22 | LM22 | 12 | C57Bl/6 | Male | Mock | 60 | - | - | | | | | | | | | | | | 3.506667 | 4.247333 | 0.264881 |
| | 23 | LM23 | 12 | C57Bl/6 | Male | Mock | 60 | - | - | | | | | | | | | | | | 3.854 | 3.427 | 0.382326 |
| | 24 | LM24 | 12 | C57Bl/6 | Male | Mock | 60 | - | - | | | | | | | | | | | | 4.7275 | 6.13 | 1.197252 |
| | 25 | LM25 | 12 | C57Bl/6 | Male | Mock | 60 | - | - | | | | | | | | | | | | 2.549 | 4.878 | 0.322 |
| | 26 | LM26 | 12 | C57Bl/6 | Female | Mock | 60 | - | - | | | | | | | | | | | | 4.1335 | 5.262 | 0.932 |
| | 27 | LM27 | 12 | C57Bl/6 | Female | Mock | 60 | - | - | | | | | | | | | | | | 4.5345 | 7.163 | 1.43 |
| | 28 | LM28 | 12 | C57Bl/6 | Female | Mock | 60 | - | - | | | | | | | | | | | | 4.8765 | 3.297 | 0.987 |
| | 29 | LM29 | 12 | C57Bl/6 | Female | Mock | 60 | - | - | | | | | | | | | | | | 3.673 | 10.5745 | 1.21 |
| | 30 | LM30 | 12 | C57Bl/6 | Female | Mock | 60 | - | - | | | | | | | | | | | | #DIV/0! | | 1.423 |
| | 31 | LM31 | 12 | C57Bl/6 | Male | MA30 (3000 FFU | 60 | - | - | | | | | | | | | | | | 8.928 | 12.015 | 1.2165 |
| | 32 | LM32 | 12 | C57Bl/6 | Male | MA30 (3000 FFU | 60 | - | - | | | | | | | | | | | | 9.4365 | 12.0735 | 1.6365 |
| | 33 | LM33 | 12 | C57Bl/6 | Male | MA30 (3000 FFU | 60 | - | - | | | | | | | | | | | | 10.974 | 11.1125 | 1.142433 |
| | 34 | LM34 | 12 | C57Bl/6 | Male | MA30 (3000 FFU | 60 | - | - | | | | | | | | | | | | 12.28333 | 10.55 | 1.148703 |
| | 35 | LM35 | 12 | C57Bl/6 | Male | MA30 (3000 FFU | 60 | - | - | | | | | | | | | | | | 9.77 | 9.213 | 1.525 |
| | 36 | LM36 | 12 | C57Bl/6 | Female | MA30 (3000 FFU | 60 | - | - | | | | | | | | | | | | 9.549 | 9.8985 | 2.434 |
| | 37 | LM37 | 12 | C57Bl/6 | Female | MA30 (3000 FFU | 60 | - | - | | | | | | | | | | | | 9.6065 | 9.7725 | 2.432 |
| | 38 | LM38 | 12 | C57Bl/6 | Female | MA30 (3000 FFU | 60 | - | - | | | | | | | | | | | | 11.9875 | 10.176 | 2.984 |
| | 39 | LM39 | 12 | C57Bl/6 | Female | MA30 (3000 FFU | 60 | - | - | | | | | | | | | | | | 13.8 | 13.97 | 3.12 |
| | 40 | LM40 | 12 | C57Bl/6 | Female | MA30 (3000 FFU | 60 | - | - | | | | | | | | | | | | 10.665 | 8.874 | |
| MA30 Cohot C (30dpi) | 41 | LM41 | 12 | C57Bl/6 | Male | Mock | 30 | - | - | 3.40 | 19.87 | 14.47 | 46 | 54 | 1.35 | 11 | 1.08 | 16.1 | 0.09 | 60.43 | | | |
| | 42 | LM42 | 12 | C57Bl/6 | Male | Mock | 30 | - | - | 3.67 | 17.77 | 14.72 | 55 | 60 | 1.43 | 15.3 | 1.444 | 4.6 | 0.07 | 19.59 | | | |
| | 43 | LM43 | 12 | C57Bl/6 | Male | Mock | 30 | - | - | 2.94 | 29.05 | 16.87 | 41 | 57 | 1.93 | 12.7 | 1.244 | 16.9 | 0.04 | 37.60 | | | |
| | 44 | LM44 | 12 | C57Bl/6 | Male | Mock | 30 | - | - | 4.14 | 16.98 | 6.17 | 42 | 58 | 1.97 | 17.2 | 1.276 | 22.9 | 0.96 | 37.26 | | | |
| | 45 | LM45 | 12 | C57Bl/6 | Male | Mock | 30 | - | - | 3.63 | 22.33 | 9.48 | 49 | 68 | 1.24 | 21.3 | 0.992 | 10.3 | 0.06 | 39.10 | | | |
| | 46 | LM46 | 12 | C57Bl/6 | Male | MA30 (3000 FFU | 30 | - | - | 1.79 | 54.70 | 4.83 | 53 | 44 | 1.52 | 16.1 | 1.416 | 36.1 | 0 | 72.79 | | | |
| | 47 | LM47 | 12 | C57Bl/6 | Male | MA30 (3000 FFU | 30 | - | - | 1.99 | 31.13 | 12.20 | 53 | 54 | 1.26 | 24.6 | 0.96 | 44.6 | 0.02 | 86.17 | | | |
| | 48 | LM48 | 12 | C57Bl/6 | Male | MA30 (3000 FFU | 30 | - | - | 2.43 | 44.20 | 9.28 | 56 | 39 | 1.15 | 36.9 | 0.92 | 56.9 | 0.28 | 82.44 | | | |
| | 49 | LM49 | 12 | C57Bl/6 | Male | MA30 (3000 FFU | 30 | - | - | 1.22 | 62.13 | 14.63 | 50 | 47 | 1.57 | 42.9 | 1.256 | 62.9 | 0.02 | 53.29 | | | |
| | 50 | LM50 (DEAD) | 12 | C57Bl/6 | Male | MA30 (3000 FFU | 30 | - | - | | | | | | | | | | | | | | |
| | 51 | LM51 | 12 | C57Bl/6 | Female | Mock | 30 | - | - | 3.77 | 23.82 | 8.42 | 56 | 57 | 1 | 19.3 | 0.8 | 22.4 | 0.06 | 24.33 | | | |
| | 52 | LM52 | 12 | C57Bl/6 | Female | Mock | 30 | - | - | 3.11 | 20.97 | 11.97 | 51 | 54 | 0.3 | 16.6 | 0.24 | 43.1 | 0.07 | 23.06 | | | |
| | 53 | LM53 | 12 | C57Bl/6 | Female | Mock | 30 | - | - | 4.47 | 8.40 | 10.93 | 51 | 56 | 1.01 | 20.1 | 0.6767 | 28.2 | 0.04 | 24.03 | | | |
| | 54 | LM54 | 12 | C57Bl/6 | Female | Mock | 30 | - | - | 5.15 | 8.60 | 8.35 | 51 | 63 | 0.36 | 12.5 | 0.2808 | 29.4 | 0 | 19.90 | | | |
| | 55 | LM55 | 12 | C57Bl/6 | Female | Mock | 30 | - | - | 3.91 | 19.83 | 10.90 | 54 | 65 | 0.91 | 16.2 | 0.728 | 12.4 | 0.12 | 37.87 | | | |
| | 56 | LM56 | 12 | C57Bl/6 | Female | MA30 (3000 FFU | 30 | - | - | 3.33 | 33.57 | 16.72 | 47 | 36 | 2.05 | 42.4 | 1.34 | 51.4 | 0 | 92.90 | | | |
| | 57 | LM57 | 12 | C57Bl/6 | Female | MA30 (3000 FFU | 30 | - | - | 3.40 | 27.59 | 8.88 | 57 | 53 | 2.62 | 23.1 | 1.8 | 43.1 | 0.02 | 57.81 | | | |
| | 58 | LM58 | 12 | C57Bl/6 | Female | MA30 (3000 FFU | 30 | - | - | 2.39 | 33.67 | 13.08 | 52 | 51 | 2.41 | 28.2 | 1.828 | 48.2 | 0.28 | 79.11 | | | |
| | 59 | LM59 | 12 | C57Bl/6 | Female | MA30 (3000 FFU | 30 | - | - | 3.77 | 30.67 | 7.27 | 45 | 52 | 2.9 | 29.4 | 2.42 | 39.4 | 0.02 | 75.20 | | | |
| | 60 | LM60 | 12 | C57Bl/6 | Female | MA30 (3000 FFU | 30 | - | - | 2.71 | 31.00 | 12.93 | 46 | 40 | 3.2 | 32.4 | 2.36 | 52.4 | | 53.58 | | | |
| MA30 Cohot D (30dpi) | 61 | LM61 | 12 | C57Bl/6 | Male | Mock | 60 | - | - | 3.16 | 22.40 | 25.85 | 37 | 61 | 1.83 | 16.8 | 0.86 | 29.09 | 0.12 | 30.92 | | | |
| | 62 | LM62 | 12 | C57Bl/6 | Male | Mock | 60 | - | - | 3.48 | 19.02 | 8.75 | 47 | 63 | 1.58 | 15.59 | 1.264 | 18.18 | 0.2 | 38.43 | | | |
| | 63 | LM63 | 12 | C57Bl/6 | Male | Mock | 60 | - | - | 3.83 | 12.23 | 15.05 | 52 | 68 | 1.18 | 11.42 | 0.944 | 10 | 0.63 | 38.05 | | | |
| | 64 | LM64 | 12 | C57Bl/6 | Male | Mock | 60 | - | - | 3.34 | 24.80 | 12.88 | 53 | 74 | 0.49 | 10.97 | 0.392 | 41.43 | 0 | 37.57 | | | |
| | 65 | LM65 | 12 | C57Bl/6 | Male | Mock | 60 | - | - | 3.56 | 19.60 | 33.28 | 54 | 63 | 1.1 | 17.65 | 1.1 | 5 | 0.34 | 34.25 | | | |
| | 66 | LM66 | 12 | C57Bl/6 | Male | MA30 (3000 FFU | 60 | - | - | 3.38 | 30.78 | 20.78 | 44 | 46 | 1.22 | 19.96 | 1.376 | 16 | 0.13 | 93.83 | | | |
| | 67 | LM67 | 12 | C57Bl/6 | Male | MA30 (3000 FFU | 60 | - | - | 1.93 | 36.05 | 19.75 | 39 | 49 | 1.88 | 31.11 | 0.99 | 40.45 | 0 | 88.86 | | | |
| | 68 | LM68 | 12 | C57Bl/6 | Male | MA30 (3000 FFU | 60 | - | - | 3.18 | 33.02 | 23.28 | 45 | 42 | 1.24 | 15.29 | 0.992 | 30.83 | 0.07 | 88.67 | | | |
| | 69 | LM69 | 12 | C57Bl/6 | Male | MA30 (3000 FFU | 60 | - | - | 2.48 | 26.82 | 30.77 | 55 | 59 | 1.7 | 19.32 | 1.36 | 25 | 0.12 | 93.43 | | | |
| | 70 | LM70 (Dead) | 12 | C57Bl/6 | Male | MA30 (3000 FFU | 60 | - | - | | | | | | | | | | | | | | |
| | 71 | LM71 | 12 | C57Bl/6 | Female | Mock | 60 | - | - | 3.65 | 9.77 | 26.05 | 57 | 66 | 0.75 | 17.5 | 0.6 | 25.8 | 0.03 | 35.93 | | | |
| | 72 | LM72 | 12 | C57Bl/6 | Female | Mock | 60 | - | - | 4.88 | 13.33 | 10.93 | 54 | 69 | 1.36 | 17.32 | 1.088 | 31 | 0.41 | 22.50 | | | |
| | 73 | LM73 | 12 | C57Bl/6 | Female | Mock | 60 | - | - | 3.61 | 25.37 | 18.13 | 47 | 64 | 1.27 | 19.67 | 1.016 | 24 | 0.2 | 35.99 | | | |
| | 74 | LM74 | 12 | C57Bl/6 | Female | Mock | 60 | - | - | 3.63 | 17.02 | 13.98 | | 62 | 2.17 | 16.16 | 1.736 | 18 | 0.02 | 39.49 | | | |
| | 75 | LM75 | 12 | C57Bl/6 | Female | Mock | 60 | - | - | 3.21 | 22.12 | 33.17 | | 61 | 1.2 | 15.09 | 0.96 | 21 | 0.3 | 33.64 | | | |
| | 76 | LM76 | 12 | C57Bl/6 | Female | MA30 (3000 FFU | 60 | - | - | 2.39 | 36.87 | 18.60 | 45 | 49 | 1.06 | 22.28 | 1.848 | 23.33 | 0.01 | 96.95 | | | |
| | 77 | LM77 | 12 | C57Bl/6 | Female | MA30 (3000 FFU | 60 | - | - | 3.68 | 33.63 | 20.18 | 54 | 58 | 1.74 | 14.48 | 1.392 | 36 | 0.09 | 75.63 | | | |
| | 78 | LM78 | 12 | C57Bl/6 | Female | MA30 (3000 FFU | 60 | - | - | 2.92 | 37.00 | 11.80 | 51 | 45 | 2.32 | 19.13 | 1.856 | 31.43 | 0.3 | 99.60 | | | |
| | 79 | LM79 | 12 | C57Bl/6 | Female | MA30 (3000 FFU | 60 | - | - | 3.15 | 25.72 | 21.08 | 40 | 31 | 2.71 | 26.39 | 2.168 | 51 | 0.23 | 86.99 | | | |
| | 80 | LM80 (DEAD) | 12 | C57Bl/6 | Female | MA30 (3000 FFU | 60 | - | - | | | | | | | | | | | | | | |
| GSK3b Cohort A | 81 | RMG158 | 8 | C57Bl/6 | Male | Mock | 30 | Veh | Prophylactic (0-30dpi) | 1.90 | 56.10 | 5.40 | ND | ND | 1.2 | 6.331699632 | 1.08 | 8.190617889 | ND | 38.73653846 | ND | ND | ND |
| | 82 | RMG159 | 8 | C57Bl/6 | Male | Mock | 30 | Veh | Prophylactic (0-30dpi) | 2.47 | 45.07 | 13.53 | ND | ND | 0.94 | 5.950988973 | 0.83 | 7.610187292 | ND | 44.59230769 | ND | ND | ND |
| | 83 | RMG160 | 8 | C57Bl/6 | Male | Mock | 30 | Veh | Prophylactic (0-30dpi) | 1.76 | 41.80 | 1.17 | 38 | 74.8 | 0.59 | 2.408541922 | 0.29 | 5.077017329 | ND | 33.39038462 | ND | ND | ND |
| | 84 | RMG161 | 8 | C57Bl/6 | Male | Mock | 30 | Veh | Prophylactic (0-30dpi) | 2.36 | 41.43 | 2.27 | 48 | 71.8 | 0.037 | 19.89165062 | 0.037 | 19.89165062 | ND | 45.79423077 | ND | ND | ND |
| | 85 | RMG162 | 8 | C57Bl/6 | Male | MA30 | 30 | Veh | Prophylactic (0-30dpi) | ND | ND | ND | 43 | 42.9 | 1.91 | 3.535270436 | 1.88 | 7.342377035 | ND | 50.90384615 | ND | ND | ND |
| | 86 | RMG163 | 8 | C57Bl/6 | Male | MA30 | 30 | Veh | Prophylactic (0-30dpi) | 2.26 | 40.30 | 5.27 | 46 | 45.7 | 2.61 | 1.441974444 | 1.46 | 5.074566778 | ND | 53.22115385 | ND | ND | ND |
| | 87 | RMG164 | 8 | C57Bl/6 | Male | MA30 | 30 | Veh | Prophylactic (0-30dpi) | 3.01 | 25.60 | 8.03 | 47 | 41.1 | 2.54 | 2.296866795 | 1.95 | 6.96306669 | ND | 87.17692308 | ND | ND | ND |
| | 88 | RMG165 | 8 | C57Bl/6 | Male | MA30 | 30 | Veh | Prophylactic (0-30dpi) | 3.35 | 17.60 | 7.67 | 57 | 32.5 | 1.92 | 1.141081743 | 2.39 | 2.712235253 | ND | 96.88461538 | ND | ND | ND |
| | 89 | RMG166 | 8 | C57Bl/6 | Male | Mock | 30 | 8mg/kg/day | Prophylactic (0-30dpi) | 1.88 | 47.53 | 1.40 | ND | ND | 1.22 | 7.91195519 | 0.93 | 9.283913881 | ND | 20.81346154 | ND | ND | ND |
| | 90 | RMG167 | 8 | C57Bl/6 | Male | Mock | 30 | 8mg/kg/day | Prophylactic (0-30dpi) | 2.33 | 37.00 | 16.13 | 56 | 64.1 | 1.27 | 8.121127254 | 0.67 | 8.809907229 | ND | 47.075 | ND | ND | ND |
| | 91 | RMG168 | 8 | C57Bl/6 | Male | Mock | 30 | 8mg/kg/day | Prophylactic (0-30dpi) | 2.30 | 41.80 | 18.87 | 45 | 64.4 | 0.65 | 2.727463679 | 0.28 | 6.000350079 | ND | 27.825 | ND | ND | ND |
| | 92 | RMG169 | 8 | C57Bl/6 | Male | Mock | 30 | 8mg/kg/day | Prophylactic (0-30dpi) | 2.70 | 32.70 | 12.17 | 41 | 86.0 | 1.16 | 7.075617014 | 1.17 | 9.437073342 | ND | 49.39230769 | ND | ND | ND |
| | 93 | RMG170 | 8 | C57Bl/6 | Male | MA30 | 30 | 8mg/kg/day | Prophylactic (0-30dpi) | 2.10 | 48.83 | 28.60 | 39 | 55.7 | 1.81 | 3.84386487 | 1.09 | 7.218099072 | ND | 42.21923077 | ND | ND | ND |
| | 94 | RMG171 | 8 | C57Bl/6 | Male | MA30 | 30 | 8mg/kg/day | Prophylactic (0-30dpi) | 4.10 | 22.03 | 84.27 | 47 | 58.8 | 0.99 | 3.985471731 | 0.75 | 7.493786102 | ND | 80.63846154 | ND | ND | ND |
| | 95 | RMG172 | 8 | C57Bl/6 | Male | MA30 | 30 | 8mg/kg/day | Prophylactic (0-30dpi) | 4.02 | 14.83 | 12.13 | 50 | 58.4 | 1.13 | 4.632417294 | 0.73 | 8.26413443 | ND | 33.10961538 | ND | ND | ND |
| | 96 | RMG173 | 8 | C57Bl/6 | Male | MA30 | 30 | 8mg/kg/day | Prophylactic (0-30dpi) | 3.10 | 36.80 | 95.10 | 39 | 65.8 | 1.51 | 5.996849291 | 1.22 | 7.775949589 | ND | 61.79038462 | ND | ND | ND |
| | 97 | RMG174 | 8 | C57Bl/6 | Male | Mock | 30 | 24mg/kg/day | Prophylactic (0-30dpi) | 3.27 | 18.90 | 13.93 | 45 | 68.3 | 1.21 | 5.344127429 | 0.98 | 8.469105549 | ND | 27.58461538 | ND | ND | ND |
| | 98 | RMG175 | 8 | C57Bl/6 | Male | Mock | 30 | 24mg/kg/day | Prophylactic (0-30dpi) | 3.19 | 30.13 | 16.27 | 42 | 60.2 | 1.36 | 6.382110975 | 1.2 | 8.407666725 | ND | 31.90192308 | ND | ND | ND |
| | 99 | RMG176 | 8 | C57Bl/6 | Male | Mock | 30 | 24mg/kg/day | Prophylactic (0-30dpi) | 2.18 | 35.10 | 8.30 | 50 | 50.0 | 0.15 | 8.345352704 | 0.12 | 12.08331875 | ND | 38.62692308 | ND | ND | ND |
| | 100 | RMG177 | 8 | C57Bl/6 | Male | Mock | 30 | 24mg/kg/day | Prophylactic (0-30dpi) | 2.65 | 28.03 | 11.17 | 61 | 53.2 | 0.31 | 8.183616314 | 0.27 | 10.88902503 | ND | 48.99807692 | ND | ND | ND |
| | 101 | RMG178 | 8 | C57Bl/6 | Male | MA30 | 30 | 24mg/kg/day | Prophylactic (0-30dpi) | 1.57 | 52.77 | 1.30 | 42 | 66.3 | 1.01 | 4.375284439 | 0.78 | 7.199719937 | ND | 56.34038462 | ND | ND | ND |
| | 102 | RMG179 | 8 | C57Bl/6 | Male | MA30 | 30 | 24mg/kg/day | Prophylactic (0-30dpi) | 3.84 | 12.03 | 18.83 | 41 | 61.5 | 1.16 | 4.703133205 | 1.13 | 7.588657448 | ND | 35.11923077 | ND | ND | ND |
| | 103 | RMG180 | 8 | C57Bl/6 | Male | MA30 | 30 | 24mg/kg/day | Prophylactic (0-30dpi) | 2.06 | 43.43 | 9.53 | 53 | 65.9 | 0.74 | 2.336600735 | 0.35 | 4.843164712 | ND | 46.28653846 | ND | ND | ND |
| | 104 | RMG181 | 8 | C57Bl/6 | Male | MA30 | 30 | 24mg/kg/day | Prophylactic (0-30dpi) | | | | | | | | | | | | | | |
| | 105 | RMG182 | 8 | C57Bl/6 | Male | Mock | 30 | 72mg/kg/day | Prophylactic (0-30dpi) | 1.98 | 49.93 | | 40 | 85.7 | 0.66 | 4.870995974 | 0.52 | 7.489935235 | ND | 6.673076923 | ND | ND | ND |
| | 106 | RMG183 | 8 | C57Bl/6 | Male | Mock | 30 | 72mg/kg/day | Prophylactic (0-30dpi) | 2.63 | 33.83 | 5.33 | 50 | 76.1 | 0.93 | 3.873796604 | 0.67 | 6.641344302 | ND | 41.06538462 | ND | ND | ND |
| | 107 | RMG184 | 8 | C57Bl/6 | Male | Mock | 30 | 72mg/kg/day | Prophylactic (0-30dpi) | 1.73 | 53.67 | 8.53 | 40 | 29.4 | 0.09 | 8.92333275 | 0.079 | 10.37528444 | ND | 32.48653846 | ND | ND | ND |
| | 108 | RMG185 | 8 | C57Bl/6 | Male | Mock | 30 | 72mg/kg/day | Prophylactic (0-30dpi) | 2.59 | 36.53 | 22.13 | 44 | 51.3 | 1.13 | 6.688779975 | 1.17 | 9.34937861 | ND | 10.23461538 | ND | ND | ND |
| | 109 | RMG186 | 8 | C57Bl/6 | Male | MA30 | 30 | 72mg/kg/day | Prophylactic (0-30dpi) | 2.45 | 38.00 | 13.70 | 59 | 68.4 | 1.14 | 4.72151234 | 0.92 | 7.489060039 | ND | 30.33269231 | ND | ND | ND |
| | 110 | RMG187 | 8 | C57Bl/6 | Male | MA30 | 30 | 72mg/kg/day | Prophylactic (0-30dpi) | 2.55 | 32.33 | 5.00 | 57 | 50.0 | 0.96 | 1.832662349 | 0.77 | 6.76982321 | ND | 42.02115385 | ND | ND | ND |
| | 111 | RMG188 | 8 | C57Bl/6 | Male | MA30 | 30 | 72mg/kg/day | Prophylactic (0-30dpi) | | | | | | | | | | | | | | |
| | 112 | RMG189 | 8 | C57Bl/6 | Male | MA30 | 30 | 72mg/kg/day | Prophylactic (0-30dpi) | | | | | | | | | | | | | | |
| GSK3b Cohort B | 113 | RMG190 | 8 | C57Bl/6 | Male | Mock | 30 | Veh | Prophylactic (0-30dpi) | 2.40 | 31.53 | 12.03 | 29 | 52.5 | 1.45 | 8.129936306 | 1.08495 | 10.83800187 | ND | 50.66666667 | 5.3273 | 6.3686 | 0.7116 |
| | 114 | RMG191 | 8 | C57Bl/6 | Male | Mock | 30 | Veh | Prophylactic (0-30dpi) | 3.59 | 12.37 | 6.47 | 48 | 62.9 | 1.38 | 11.78471338 | 1.38 | 12.95658263 | ND | 28.09787234 | 5.27 | 9.0925 | 0.7 |
| | 115 | RMG192 | 8 | C57Bl/6 | Male | Mock | 30 | Veh | Prophylactic (0-30dpi) | 2.96 | 25.73 | 16.60 | 52 | 60.9 | 2.09 | 9.022080679 | 0.57397 | 13.45658263 | ND | 29.0822695 | 5.948 | 8.4836 | 1.75 |
| | 116 | RMG193 | 8 | C57Bl/6 | Male | Mock | 30 | Veh | Prophylactic (0-30dpi) | 2.25 | 44.50 | 11.30 | 48 | 69.5 | 1.22 | 5.132059448 | 1.3748 | 9.634453782 | ND | 28.38439716 | 6.486 | 8.102 | 0.781 |
| | 117 | RMG194 | 8 | C57Bl/6 | Male | MA30 | 30 | Veh | Prophylactic (0-30dpi) | 1.73 | 51.07 | 6.57 | 73 | 59.9 | 3.2 | 11.28832272 | 2.3062 | 15.33239963 | ND | 78.56453901 | 13.509 | 13.939 | 2.92 |
| | 118 | RMG195 | 8 | C57Bl/6 | Male | MA30 | 30 | Veh | Prophylactic (0-30dpi) | 2.38 | 39.37 | 11.13 | 36 | 37.1 | 4.16 | 6.264118896 | 2.34408 | 12.10877684 | ND | 117.3489362 | 11.03 | 13.734 | 3.14 |
| | 119 | RMG196 | 8 | C57Bl/6 | Male | MA30 | 30 | Veh | Prophylactic (0-30dpi) | ND | | | ND | ND | | | | | | | | | |
| | 120 | RMG197 | 8 | C57Bl/6 | Male | MA30 | 30 | Veh | Prophylactic (0-30dpi) | 3.80 | 15.83 | 12.83 | 55 | 34.7 | 4.07 | 5.611464968 | 2.14489 | 9.306722689 | ND | 79.38865248 | 11.104 | 13.234 | 3.11 |
| | 121 | RMG198 | 8 | C57Bl/6 | Male | Mock | 30 | 8mg/kg/day | Prophylactic (0-30dpi) | 1.87 | 50.07 | 21.23 | 47 | 69.1 | | 10.7358811 | 2.36915* | 18.49486461 | ND | 13.05390071 | 6.547 | 9.64 | 1.309 |
| | 122 | RMG199 | 8 | C57Bl/6 | Male | Mock | 30 | 8mg/kg/day | Prophylactic (0-30dpi) | 3.03 | 20.87 | 9.20 | 61 | 66.8 | 2.21 | 11.71889597 | 1.78789 | 15.9318394 | ND | 28.1035461 | 7.785 | 7.0765 | 1.04 |
| | 123 | RMG200 | 8 | C57Bl/6 | Male | Mock | 30 | 8mg/kg/day | Prophylactic (0-30dpi) | 3.34 | 26.03 | 15.60 | 47 | 51.8 | 2.45 | 8.79447983 | 1.59005 | 16.13071895 | ND | 32.42411348 | 6.826 | 6.1023 | 1.12 |
| | 124 | RMG201 | 8 | C57Bl/6 | Male | Mock | 30 | 8mg/kg/day | Prophylactic (0-30dpi) | 2.89 | 26.67 | 23.07 | 52 | 66.9 | 1.64 | 15.46072187 | 1.15744 | 19.88748833 | ND | 18.74609929 | 6.061 | ND | 1.07 |
| | 125 | RMG202 | 8 | C57Bl/6 | Male | MA30 | 30 | 8mg/kg/day | Prophylactic (0-30dpi) | 1.84 | 46.37 | 0.83 | 6.9 | 71.2 | 2.71 | 9.175796178 | 2.01624 | 13.62698413 | ND | 47.15319149 | 10.479 | 8.2643 | 2.3035 |
| | 126 | RMG203 | 8 | C57Bl/6 | Male | MA30 | 30 | 8mg/kg/day | Prophylactic (0-30dpi) | 2.58 | 33.77 | 10.67 | 63 | 53.2 | 3.39 | 6.236093418 | 2.56376 | 10.36834734 | ND | 41.10638298 | 8.07 | 8.9973 | 3.12 |
| | 127 | RMG204 | 8 | C57Bl/6 | Male | MA30 | 30 | 8mg/kg/day | Prophylactic (0-30dpi) | 2.74 | 34.40 | 11.23 | 53 | 56.9 | 3.66 | 5.466242038 | 1.89588 | 10.77404295 | ND | 62.10638298 | 9.94 | 5.1514 | 1.7536 |
| | 128 | RMG205 | 8 | C57Bl/6 | Male | MA30 | 30 | 8mg/kg/day | Prophylactic (0-30dpi) | 2.62 | 39.90 | 8.90 | 40 | 66.5 | 3.09 | 8.749469214 | 2.38856 | 17.30999066 | ND | 40.5106383 | 12.41 | 9.465 | 1.717 |
| | 129 | RMG206 | 8 | C57Bl/6 | Male | Mock | 30 | 24mg/kg/day | Prophylactic (0-30dpi) | 2.19 | 45.63 | 17.83 | 55 | 66.6 | 1.87 | 5.740976645 | 1.4025 | 8.41503268 | ND | 40.00851064 | 5.68 | 3.136 | 0.418 |
| | 130 | RMG207 | 8 | C57Bl/6 | Male | Mock | 30 | 24mg/kg/day | Prophylactic (0-30dpi) | 2.81 | 26.87 | 7.93 | 57 | 67.3 | 1.68 | 9.056475584 | 0.99624 | 17.6844071 | ND | 36.64822695 | 7.02 | 6.354 | 0.8715 |
| | 131 | RMG208 | 8 | C57Bl/6 | Male | Mock | 30 | 24mg/kg/day | Prophylactic (0-30dpi) | 2.91 | 29.83 | 6.27 | 53 | 69.5 | 1.18 | 6.756687898 | 0.8319 | 9.630718954 | ND | 45.4893617 | 7.18 | 6.978 | 0.898 |
| | 132 | RMG209 | 8 | C57Bl/6 | Male | Mock | 30 | 24mg/kg/day | Prophylactic (0-30dpi) | 2.74 | 36.90 | 7.20 | 60 | 60.4 | 1.33 | 4.494692144 | 0.98901 | 11.54715219 | ND | 42.96737589 | ND | ND | 0.9235 |
| | 133 | RMG210 | 8 | C57Bl/6 | Male | MA30 | 30 | 24mg/kg/day | Prophylactic (0-30dpi) | 2.93 | 31.90 | 5.07 | 25 | 62.9 | 1.21 | 7.073460722 | 0.90508 | 10.06255836 | ND | 30.60992908 | 7.525 | 8.316 | 1.538 |
| | 134 | RMG211 | 8 | C57Bl/6 | Male | MA30 | 30 | 24mg/kg/day | Prophylactic (0-30dpi) | 3.63 | 34.57 | 8.93 | 49 | 62.6 | 2.23 | 4.939278132 | 1.38483 | 9.532679739 | ND | 53.11489362 | 8.85 | 8.854 | 2.536 |
| | 135 | RMG212 | 8 | C57Bl/6 | Male | MA30 | 30 | 24mg/kg/day | Prophylactic (0-30dpi) | 4.02 | 24.50 | 6.20 | 52 | 59.0 | 1.75 | 3.126963907 | 0.339 | 3.686741363 | ND | 36.99432624 | 9.561 | 9.561 | 1.798 |
| | 136 | RMG213 | 8 | C57Bl/6 | Male | MA30 | 30 | 24mg/kg/day | Prophylactic (0-30dpi) | 2.56 | 32.00 | 32.90 | 50 | 58.3 | 2.33 | 7.256475584 | 1.53314 | 11.24323063 | ND | 33.25531915 | 10.16 | 10.168 | 1.78 |
| | 137 | RMG214 | 8 | C57Bl/6 | Male | Mock | 30 | 72mg/kg/day | Prophylactic (0-30dpi) | 1.23 | 59.83 | 9.83 | ND | ND | 0.56 | 12.41146497 | 0.25312 | 35.05322129 | ND | 38.59716312 | 5.94 | 3.9656 | 0.786 |
| | 138 | RMG215 | 8 | C57Bl/6 | Male | Mock | 30 | 72mg/kg/day | Prophylactic (0-30dpi) | 2.14 | 42.97 | 1.60 | 27 | 68.5 | 0.65 | 12.35881104 | 0.45825 | 21.00046685 | ND | 48.17304965 | 4.69 | 5.368 | 1.14 |
| | 139 | RMG216 | 8 | C57Bl/6 | Male | Mock | 30 | 72mg/kg/day | Prophylactic (0-30dpi) | 1.67 | 43.50 | 1.27 | 57 | 55.7 | 0.97 | 11.77834395 | 0.8051 | 17.57469655 | ND | 20.45957447 | 6.69 | 7.3 | 1.02 |
| | 140 | RMG217 | 8 | C57Bl/6 | Male | Mock | 30 | 72mg/kg/day | Prophylactic (0-30dpi) | 1.46 | 48.73 | 1.63 | 57 | 71.1 | 1.08 | 9.024203822 | 0.70956 | 14.56069094 | ND | 31.90780142 | 5.93 | 5.001 | ND |
| | 141 | RMG218 | 8 | C57Bl/6 | Male | MA30 | 30 | 72mg/kg/day | Prophylactic (0-30dpi) | 1.78 | 45.73 | 8.90 | 49 | 66.1 | 1.52 | 5.476008493 | 0.96936 | 7.289915966 | ND | 28.94609929 | 9.904 | 11.778 | 2.54 |
| | 142 | RMG219 | 8 | C57Bl/6 | Male | MA30 | 30 | 72mg/kg/day | Prophylactic (0-30dpi) | ND | | | ND | ND | | | | | | | | | |
| | 143 | RMG220 | 8 | C57Bl/6 | Male | MA30 | 30 | 72mg/kg/day | Prophylactic (0-30dpi) | 2.02 | 38.10 | 18.17 | 34 | 53.5 | 2.22 | 5.672611465 | 0.89244 | 9.716619981 | ND | 39.27943262 | 7.542 | 8.3473 | 1.944 |
| | 144 | RMG221 | 8 | C57Bl/6 | Male | MA30 | 30 | 72mg/kg/day | Prophylactic (0-30dpi) | 2.56 | 34.70 | 6.57 | 31 | 64.2 | 0.96 | 10.94012739 | 0.792 | 14.26143791 | ND | 37.89078014 | 10.615 | 8.7533 | 1.611 |

| | | | | | | | | | | | | | | | | | | | | | | | | |
|---|---|---|---|---|---|---|---|---|---|---|---|---|---|---|---|---|---|---|---|---|---|---|---|---|
| GSK3b Cohort C | 145 | RMG222 | 8 | C57Bl/6 | Male | Mock | 30 | Veh | Therapeutic (23-30dpi) | | 3.62 | 23.27 | 18.00 | 40.3 | 60.7 | 4.94 % | ND | 86.1 % | ND | ND | 24.33581395 | ND | ND | ND |
| | 146 | RMG223 | 8 | C57Bl/6 | Male | Mock | 30 | Veh | Therapeutic (23-30dpi) | | 2.20 | 43.27 | 82.97 | 50.7 | 66.5 | 0.55 % | ND | 84.6 % | ND | ND | 20.9827907 | ND | ND | ND |
| | 147 | RMG224 | 8 | C57Bl/6 | Male | Mock | 30 | Veh | Therapeutic (23-30dpi) | | 2.82 | 18.47 | 9.00 | 50.1 | 73.6 | 3.40 % | ND | 92.7 % | ND | ND | 28.03581395 | ND | ND | ND |
| | 148 | RMG225 | 8 | C57Bl/6 | Male | Mock | 30 | Veh | Therapeutic (23-30dpi) | | 3.48 | 26.77 | 89.70 | 55.7 | 62.3 | 2.38 % | ND | 86.3 % | ND | ND | 39.32790698 | ND | ND | ND |
| | 149 | RMG226 | 8 | C57Bl/6 | Male | Mock | 30 | 8mg/kg/day | Therapeutic (23-30dpi) | | 3.65 | 30.57 | 12.87 | 54.2 | 52.6 | 3.58 % | ND | 88.6 % | ND | ND | 24.13590361 | ND | ND | ND |
| | 150 | RMG227 | 8 | C57Bl/6 | Male | Mock | 30 | 8mg/kg/day | Therapeutic (23-30dpi) | | 2.39 | 37.57 | 10.30 | 49.4 | 62.6 | 0.96 % | ND | 83.0 % | ND | ND | 29.23302326 | ND | ND | ND |
| | 151 | RMG228 | 8 | C57Bl/6 | Male | Mock | 30 | 8mg/kg/day | Therapeutic (23-30dpi) | | 4.58 | 21.37 | 18.57 | 48.3 | 69.1 | 1.57 % | ND | 95.5 % | ND | ND | 29.92708861 | ND | ND | ND |
| | 152 | RMG229 | 8 | C57Bl/6 | Male | Mock | 30 | 8mg/kg/day | Therapeutic (23-30dpi) | | 3.22 | 35.07 | 7.67 | 40.4 | 55.1 | 1.11 % | ND | 93.1 % | ND | ND | 25.8364557 | ND | ND | ND |
| | 153 | RMG230 | 8 | C57Bl/6 | Male | Mock | 30 | 24mg/kg/day | Therapeutic (23-30dpi) | | 3.84 | 34.23 | 3.60 | 53.6 | 45.5 | 4.07 % | ND | 89.4 % | ND | ND | 21.79696203 | ND | ND | ND |
| | 154 | RMG231 | 8 | C57Bl/6 | Male | Mock | 30 | 24mg/kg/day | Therapeutic (23-30dpi) | | 2.21 | 5.67 | 5.07 | 49.8 | 54.1 | 3.27 % | ND | 89.4 % | ND | ND | 26.49164557 | ND | ND | ND |
| | 155 | RMG232 | 8 | C57Bl/6 | Male | Mock | 30 | 24mg/kg/day | Therapeutic (23-30dpi) | | 2.89 | 39.27 | 5.17 | 43.2 | 42.2 | 1.32 % | ND | 94.5 % | ND | ND | 27.74734177 | ND | ND | ND |
| | 156 | RMG233 | 8 | C57Bl/6 | Male | Mock | 30 | 24mg/kg/day | Therapeutic (23-30dpi) | | 3.00 | 39.23 | 7.63 | 48.8 | 51.4 | 1.09 % | ND | 91.4 % | ND | ND | 32.88976744 | ND | ND | ND |
| | 157 | RMG234 | 8 | C57Bl/6 | Male | Mock | 30 | 72mg/kg/day | Therapeutic (23-30dpi) | | 3.01 | 34.63 | 17.17 | 54.3 | 42.7 | 1.27 % | ND | 81.3 % | ND | ND | 21.84632911 | ND | ND | ND |
| | 158 | RMG235 | 8 | C57Bl/6 | Male | Mock | 30 | 72mg/kg/day | Therapeutic (23-30dpi) | | 1.69 | 57.07 | 1.90 | 50.5 | 52.7 | 1.63 % | ND | 91.1 % | ND | ND | 20.79443038 | ND | ND | ND |
| | 159 | RMG236 | 8 | C57Bl/6 | Male | Mock | 30 | 72mg/kg/day | Therapeutic (23-30dpi) | | 2.76 | 41.33 | 11.17 | 44.5 | 63.8 | 4.18 % | ND | 95.0 % | ND | ND | 24.13670886 | ND | ND | ND |
| | 160 | RMG237 | 8 | C57Bl/6 | Male | MA30 | 30 | Veh | Therapeutic (23-30dpi) | | 2.47 | 40.10 | 4.97 | 44.9 | 33.7 | 2.07 % | ND | 88.1 % | ND | ND | 66.1224 | ND | ND | ND |
| | 161 | RMG238 | 8 | C57Bl/6 | Male | MA30 | 30 | Veh | Therapeutic (23-30dpi) | | 2.55 | 41.90 | 7.80 | 50.3 | 29.4 | 0.74 % | ND | 85.2 % | ND | ND | 44.25510204 | ND | ND | ND |
| | 162 | RMG239 | 8 | C57Bl/6 | Male | MA30 | 30 | Veh | Therapeutic (23-30dpi) | | 3.81 | 18.77 | 14.20 | 51.9 | 36.4 | 3.15 % | ND | 96.0 % | ND | ND | 91.83652174 | ND | ND | ND |
| | 163 | RMG240 | 8 | C57Bl/6 | Male | MA30 | 30 | Veh | Therapeutic (23-30dpi) | | 2.26 | 41.27 | 12.70 | 52.4 | 52.7 | 1.71 % | ND | 89.7 % | ND | ND | 75.17913043 | ND | ND | ND |
| | 164 | RMG241 | 8 | C57Bl/6 | Male | MA30 | 30 | 8mg/kg/day | Therapeutic (23-30dpi) | | 3.37 | 24.23 | 11.30 | 44.2 | 55.4 | 3.77 % | ND | 88.9 % | ND | ND | 57.65304348 | ND | ND | ND |
| | 165 | RMG242 | 8 | C57Bl/6 | Male | MA30 | 30 | 8mg/kg/day | Therapeutic (23-30dpi) | | 2.48 | 39.80 | 2.90 | 48.7 | 50.4 | 2.06 % | ND | 95.3 % | ND | ND | 41.46086957 | ND | ND | ND |
| | 166 | RMG243 | 8 | C57Bl/6 | Male | MA30 | 30 | 8mg/kg/day | Therapeutic (23-30dpi) | | 2.19 | 49.67 | 10.40 | 46.6 | 38.3 | 1.36 % | ND | 91.8 % | ND | ND | 64.83565217 | ND | ND | ND |
| | 167 | RMG244 | 8 | C57Bl/6 | Male | MA30 | 30 | 8mg/kg/day | Therapeutic (23-30dpi) | | 2.12 | 51.97 | 2.83 | 52.2 | 49.6 | 2.32 % | ND | 93.5 % | ND | ND | 44.6573913 | ND | ND | ND |
| | 168 | RMG245 | 8 | C57Bl/6 | Male | MA30 | 30 | 24mg/kg/day | Therapeutic (23-30dpi) | | 2.03 | 49.80 | 18.40 | 59.6 | 62.5 | 0.63 % | ND | 95.0 % | ND | ND | 39.90086957 | ND | ND | ND |
| | 169 | RMG246 | 8 | C57Bl/6 | Male | MA30 | 30 | 24mg/kg/day | Therapeutic (23-30dpi) | | 3.19 | 41.03 | 20.80 | 41.7 | 45.2 | 3.35 % | ND | 84.4 % | ND | ND | 54.79391304 | ND | ND | ND |
| | 170 | RMG247 | 8 | C57Bl/6 | Male | MA30 | 30 | 24mg/kg/day | Therapeutic (23-30dpi) | | 3.13 | 27.70 | 28.87 | 52.5 | 74.0 | 1.02 % | ND | 89.6 % | ND | ND | 49.38 | ND | ND | ND |
| | 171 | RMG248 | 8 | C57Bl/6 | Male | MA30 | 30 | 24mg/kg/day | Therapeutic (23-30dpi) | | 1.87 | 9.10 | 3.73 | 51.1 | 60.6 | 1.13 % | ND | 91.9 % | ND | ND | 39.36216216 | ND | ND | ND |
| | 172 | RMG249 | 8 | C57Bl/6 | Male | MA30 | 30 | 72mg/kg/day | Therapeutic (23-30dpi) | | 2.12 | 54.67 | 2.20 | 26.8 | 40.9 | 1.26 % | ND | 86.0 % | ND | ND | 33.43813953 | ND | ND | ND |
| | 173 | RMG250 | 8 | C57Bl/6 | Male | MA30 | 30 | 72mg/kg/day | Therapeutic (23-30dpi) | | 4.16 | 24.40 | 8.33 | 48.2 | 58.0 | 0.84 % | ND | 96.4 % | ND | ND | 41.37548387 | ND | ND | ND |
| | 174 | RMG251 | 8 | C57Bl/6 | Male | MA30 | 30 | 72mg/kg/day | Therapeutic (23-30dpi) | | 3.70 | 28.00 | 15.33 | 51.6 | 65.4 | 0.91 % | ND | 84.1 % | ND | ND | 55.22444444 | ND | ND | ND |
| | 175 | RMG252 | 8 | C57Bl/6 | Male | Mock 5dpi | 6 | - | - | | 2.68 | 34.80 | 13.17 | | | 1.46 % | ND | 87.0 % | ND | ND | 33.97767442 | ND | ND | ND |
| | 176 | RMG253 | 8 | C57Bl/6 | Male | Mock 5dpi | 6 | - | - | | 2.59 | 29.10 | 9.43 | | | 1.38 % | ND | 87.1 % | ND | ND | 23.66511628 | ND | ND | ND |
| | 177 | RMG254 | 8 | C57Bl/6 | Male | Mock 5dpi | 6 | - | - | | 3.65 | 25.70 | 14.27 | | | 1.31 % | ND | 87.5 % | ND | ND | 38.53534884 | ND | ND | ND |
| | 178 | RMG255 | 8 | C57Bl/6 | Male | Mock 5dpi | 6 | - | - | | 2.28 | 40.73 | 6.40 | | | 1.20 % | ND | 93.9 % | ND | ND | 32.92 | ND | ND | ND |
| | 179 | RMG256 | 8 | C57Bl/6 | Male | Mock 5dpi | 6 | - | - | | ND | ND | ND | | | 0.49 % | ND | 88.9 % | ND | ND | 26.69534884 | ND | ND | ND |
| | 180 | RMG257 | 8 | C57Bl/6 | Male | MA30 5dpi | 6 | - | - | | 0.20 | 92.97 | 0.00 | | | | | | | | | ND | ND | ND |
| | 181 | RMG258 | 8 | C57Bl/6 | Male | MA30 5dpi | 6 | - | - | | 1.13 | 75.17 | 1.40 | | | 0.29 | ND | 87.7 | ND | ND | 94.07176471 | ND | ND | ND |
| | 182 | RMG259 | 8 | C57Bl/6 | Male | MA30 5dpi | 6 | - | - | | 1.29 | 60.33 | 2.27 | | | | | | | | | ND | ND | ND |
| | 183 | RMG260 | 8 | C57Bl/6 | Male | MA30 5dpi | 6 | - | - | | 2.41 | 47.90 | 7.63 | | | 0.28 % | ND | 87.8 % | ND | ND | 69.85882353 | ND | ND | ND |
| | 184 | RMG261 | 8 | C57Bl/6 | Male | MA30 5dpi | 6 | - | - | | 0.26 | 87.97 | 1.20 | | | | | | | | | ND | ND | ND |
| GSK3b Cohort D | 185 | RMG262 | 8 | C57Bl/6 | Male | Mock | 30 | Veh | Therapeutic (23-30dpi) | | 1.71 | 57.77 | 0.05 | 58 | 70.0 | | | | | | | 5.6005 | 2.724 | 1.561 |
| | 186 | RMG263 | 8 | C57Bl/6 | Male | Mock | 30 | Veh | Therapeutic (23-30dpi) | | 2.73 | 13.27 | 0.04 | 49 | 49.0 | | | | | | | 2.932 | 1.0915 | 2.0455 |
| | 187 | RMG264 | 8 | C57Bl/6 | Male | Mock | 30 | Veh | Therapeutic (23-30dpi) | | 2.98 | 34.93 | 0.24 | 25 | 60.0 | | | | | | | | | 1.2745 |
| | 188 | RMG265 | 8 | C57Bl/6 | Male | Mock | 30 | Veh | Therapeutic (23-30dpi) | | 3.50 | 22.33 | 0.15 | 63 | 50.0 | | | | | | | 4.8605 | 5.2895 | 1.533 |
| | 189 | RMG266 | 8 | C57Bl/6 | Male | Mock | 30 | 8mg/kg/day | Therapeutic (23-30dpi) | | 3.14 | 34.70 | 0.06 | 47 | 58.0 | | | | | | | 4.644 | 4.532 | 0.876 |
| | 190 | RMG267 | 8 | C57Bl/6 | Male | Mock | 30 | 8mg/kg/day | Therapeutic (23-30dpi) | | 2.65 | 39.30 | 0.14 | 47 | 80.0 | | | | | | | 3.048 | 3.031 | 1.4295 |
| | 191 | RMG268 | 8 | C57Bl/6 | Male | Mock | 30 | 8mg/kg/day | Therapeutic (23-30dpi) | | 2.55 | 49.67 | 0.04 | 44 | 75.0 | | | | | | | 5.818 | 5.25 | 1.994 |
| | 192 | RMG269 | 8 | C57Bl/6 | Male | Mock | 30 | 24mg/kg/day | Therapeutic (23-30dpi) | | 2.23 | 41.97 | 0.13 | 43 | 78.0 | | | | | | | 5.2395 | 3.3615 | |
| | 193 | RMG270 | 8 | C57Bl/6 | Male | Mock | 30 | 24mg/kg/day | Therapeutic (23-30dpi) | | 2.17 | 43.53 | 0.05 | 42 | 60.0 | | | | | | | 3.8915 | 3.862 | |
| | 194 | RMG271 | 8 | C57Bl/6 | Male | Mock | 30 | 24mg/kg/day | Therapeutic (23-30dpi) | | 1.78 | 15.17 | 0.32 | 26 | 82.0 | | | | | | | 1.898 | 4.164 | 1.241 |
| | 195 | RMG272 | 8 | C57Bl/6 | Male | Mock | 30 | 24mg/kg/day | Therapeutic (23-30dpi) | | 1.75 | 56.17 | 0.01 | 40 | 57.0 | | | | | | | 4.117 | 5.845 | 1.684 |
| | 196 | RMG273 | 8 | C57Bl/6 | Male | Mock | 30 | 72mg/kg/day | Therapeutic (23-30dpi) | | 2.55 | 40.93 | 0.16 | 54 | 52.0 | | | | | | | 3.253 | 5.2865 | 1.8523 |
| | 197 | RMG274 | 8 | C57Bl/6 | Male | Mock | 30 | 72mg/kg/day | Therapeutic (23-30dpi) | | 2.65 | 37.47 | 0.07 | | | | | | | | | 4.721 | 5.059 | 2.2245 |
| | 198 | RMG275 | 8 | C57Bl/6 | Male | Mock | 30 | 72mg/kg/day | Therapeutic (23-30dpi) | | 1.92 | 36.60 | 0.32 | 61 | 61.0 | | | | | | | 3.55 | 4.873 | 2.231 |
| | 199 | RMG276 | 8 | C57Bl/6 | Male | Mock | 30 | 72mg/kg/day | Therapeutic (23-30dpi) | | 1.77 | 18.73 | 0.19 | 69 | 57.0 | | | | | | | | | 0.814333 |
| | 200 | RMG277 | 8 | C57Bl/6 | Male | MA30 | 30 | Veh | Therapeutic (23-30dpi) | | 2.65 | 29.57 | 0.09 | 33 | 43.0 | | | | | | | 12.3855 | 13.827 | 3.993 |
| | 201 | RMG278 | 8 | C57Bl/6 | Male | MA30 | 30 | Veh | Therapeutic (23-30dpi) | | 3.33 | 29.90 | 0.20 | 59 | 38.0 | | | | | | | 11.1265 | 11.7945 | 3.5433 |
| | 202 | RMG279 | 8 | C57Bl/6 | Male | MA30 | 30 | Veh | Therapeutic (23-30dpi) | | 2.63 | 36.87 | 0.07 | 33 | 40.0 | | | | | | | 15.39 | 14.924 | 4.879 |
| | 203 | RMG280 | 8 | C57Bl/6 | Male | MA30 | 30 | Veh | Therapeutic (23-30dpi) | | 3.88 | 19.00 | 0.21 | 43 | 43.0 | | | | | | | 11.455 | 13.87 | 3.508 |
| | 204 | RMG281 | 8 | C57Bl/6 | Male | MA30 | 30 | 8mg/kg/day | Therapeutic (23-30dpi) | | 2.69 | 38.77 | 0.12 | 45 | 67.0 | | | | | | | 9.886 | 5.089 | 5.8405 |
| | 205 | RMG282 | 8 | C57Bl/6 | Male | MA30 | 30 | 8mg/kg/day | Therapeutic (23-30dpi) | | 2.49 | 43.40 | 0.04 | 55 | 77.0 | | | | | | | 11.282 | 6.918 | 4.396 |
| | 206 | RMG283 | 8 | C57Bl/6 | Male | MA30 | 30 | 8mg/kg/day | Therapeutic (23-30dpi) | | 2.42 | 38.77 | 0.15 | 61 | 60.0 | | | | | | | 11.947 | 8.885 | 4.7065 |
| | 207 | RMG284 | 8 | C57Bl/6 | Male | MA30 | 30 | 24mg/kg/day | Therapeutic (23-30dpi) | | 2.00 | 60.73 | 0.03 | 50 | 65.0 | | | | | | | 12.255 | 4.231 | 3.4315 |
| | 208 | RMG285 | 8 | C57Bl/6 | Male | MA30 | 30 | 24mg/kg/day | Therapeutic (23-30dpi) | | 1.92 | 41.07 | 0.09 | 44 | 55.0 | | | | | | | 7.162 | 8.842 | 2.889 |
| | 209 | RMG286 | 8 | C57Bl/6 | Male | MA30 | 30 | 24mg/kg/day | Therapeutic (23-30dpi) | | 2.09 | 42.53 | 0.12 | 43 | 81.0 | | | | | | | | | 2.0445 |
| | 210 | RMG287 | 8 | C57Bl/6 | Male | MA30 | 30 | 24mg/kg/day | Therapeutic (23-30dpi) | | 1.60 | 61.87 | 0.02 | 42 | 92.0 | | | | | | | 5.69 | 7.132 | 2.286 |
| | 211 | RMG288 | 8 | C57Bl/6 | Male | MA30 | 30 | 72mg/kg/day | Therapeutic (23-30dpi) | | 2.13 | 52.07 | 0.03 | 71 | 93.0 | | | | | | | 3.39 | 4.986 | 1.55025 |
| | 212 | RMG289 | 8 | C57Bl/6 | Male | MA30 | 30 | 72mg/kg/day | Therapeutic (23-30dpi) | | 2.79 | 32.07 | 0.03 | 44 | 68.0 | | | | | | | 7.037 | 4.806 | 1.423 |
| | 213 | RMG290 | 8 | C57Bl/6 | Male | MA30 | 30 | 72mg/kg/day | Therapeutic (23-30dpi) | | 2.70 | 33.03 | 0.08 | 43 | 41.0 | | | | | | | | | 1.413 |
| | 214 | RMG291 | 8 | C57Bl/6 | Male | MA30 | 30 | 72mg/kg/day | Therapeutic (23-30dpi) | | 1.00 | 77.27 | 0.06 | 52 | 60.0 | | | | | | | 9.1615 | 6.218 | 1.2105 |
| | 215 | RMG292 | 8 | C57Bl/6 | Male | Mock 5dpi | 6 | - | - | | ND | ND | ND | ND | ND | | | | | | | 3.228 | 3.08325 | 1.4775 |
| | 216 | RMG293 | 8 | C57Bl/6 | Male | Mock 5dpi | 6 | - | - | | ND | ND | ND | ND | ND | | | | | | | 3.4275 | 5.9805 | 1.507 |
| | 217 | RMG294 | 8 | C57Bl/6 | Male | Mock 5dpi | 6 | - | - | | ND | ND | ND | ND | ND | | | | | | | 3.97425 | 4.28825 | 0.9825 |
| | 218 | RMG295 | 8 | C57Bl/6 | Male | Mock 5dpi | 6 | - | - | | ND | ND | ND | ND | ND | | | | | | | 3.603 | 4.643 | 1.3 |
| | 219 | RMG296 | 8 | C57Bl/6 | Male | Mock 5dpi | 6 | - | - | | ND | ND | ND | ND | ND | | | | | | | | | |
| | 220 | RMG297 | 8 | C57Bl/6 | Male | MA30 5dpi | 6 | - | - | | ND | ND | ND | ND | ND | | | | | | | 9.780999 | 7.12633 | 2.343 |
| | 221 | RMG298 | 8 | C57Bl/6 | Male | MA30 5dpi | 6 | - | - | | 0.30 | 85.53 | 0.00 | ND | ND | | | | | | | 12.3435 | 11.0745 | 2.791 |
| | 222 | RMG299 | 8 | C57Bl/6 | Male | MA30 5dpi | 6 | - | - | | 0.41 | 41.03 | 0.00 | ND | ND | | | | | | | 9.77175 | 8.18775 | 3.2696 |
| | 223 | RMG300 | 8 | C57Bl/6 | Male | MA30 5dpi | 6 | - | - | | 0.09 | 95.73 | 0.00 | ND | ND | | | | | | | 15.737 | 7.659 | 2.987 |
| | 224 | RMG301 | 8 | C57Bl/6 | Male | MA30 5dpi | 6 | - | - | | 1.54 | 67.23 | 0.03 | ND | ND | | | | | | | 15.8565 | 11.4315 | 3.618 |
| GSK3b Cohort E | 225 | RMG302 | 8 | C57Bl/6 | Male | Mock | 30 | Veh | Therapeutic (23-30dpi) | | 2.81 | 13.40 | 0.04 | 53 | 61.0 | 6.24 % | ND | 51.1 % | ND | ND | ND | | | |
| | 226 | RMG303 | 8 | C57Bl/6 | Male | Mock | 30 | Veh | Therapeutic (23-30dpi) | | 5.78 | 5.90 | 0.02 | 52 | 68.0 | 3.45 % | ND | 12.2 % | ND | ND | ND | | | |
| | 227 | RMG304 | 8 | C57Bl/6 | Male | Mock | 30 | Veh | Therapeutic (23-30dpi) | | 5.31 | 5.43 | 0.02 | 41 | 61.0 | 9.09 % | ND | 33.3 % | ND | ND | ND | | | |
| | 228 | RMG305 | 8 | C57Bl/6 | Male | Mock | 30 | Veh | Therapeutic (23-30dpi) | | 2.07 | 24.12 | 0.08 | *48 | | 15.6 % | ND | 85.7 % | ND | ND | ND | | | |
| | 229 | RMG306 | 8 | C57Bl/6 | Male | Mock | 30 | 8mg/kg/day | Therapeutic (23-30dpi) | | 2.12 | 20.63 | 0.07 | 53 | 59.0 | 3.44 % | ND | 71.7 % | ND | ND | ND | | | |
| | 230 | RMG307 | 8 | C57Bl/6 | Male | Mock | 30 | 8mg/kg/day | Therapeutic (23-30dpi) | | 3.29 | 10.95 | 0.04 | 58 | 54.0 | 1.78 % | ND | 66.1 % | ND | ND | ND | | | |
| | 231 | RMG308 | 8 | C57Bl/6 | Male | Mock | 30 | 8mg/kg/day | Therapeutic (23-30dpi) | | 3.77 | 10.78 | 0.04 | 48 | 47.0 | 8.25 % | ND | 100 % | ND | ND | ND | | | |
| | 232 | RMG309 | 8 | C57Bl/6 | Male | Mock | 30 | 24mg/kg/day | Therapeutic (23-30dpi) | | 2.90 | 18.70 | 0.06 | *50 | | 34.3 % | ND | 78.4 % | ND | ND | ND | | | |
| | 233 | RMG310 | 8 | C57Bl/6 | Male | Mock | 30 | 24mg/kg/day | Therapeutic (23-30dpi) | | 3.52 | 15.83 | 0.05 | 51 | 62.0 | 4.50 % | ND | 64.2 % | ND | ND | ND | | | |
| | 234 | RMG311 | 8 | C57Bl/6 | Male | Mock | 30 | 24mg/kg/day | Therapeutic (23-30dpi) | | 2.52 | 15.82 | 0.05 | 53 | 67.0 | 1.92 % | ND | 65.0 % | ND | ND | ND | | | |
| | 235 | RMG312 | 8 | C57Bl/6 | Male | Mock | 30 | 24mg/kg/day | Therapeutic (23-30dpi) | | 2.96 | 10.80 | 0.04 | 47 | 56.0 | 19.2 % | ND | 85.7 % | ND | ND | ND | | | |
| | 236 | RMG313 | 8 | C57Bl/6 | Male | Mock | 30 | 72mg/kg/day | Therapeutic (23-30dpi) | | 2.28 | 20.68 | 0.07 | 63.95 | 69.0 | 3.23 % | ND | 78.1 % | ND | ND | ND | | | |
| | 237 | RMG314 | 8 | C57Bl/6 | Male | Mock | 30 | 72mg/kg/day | Therapeutic (23-30dpi) | | 2.56 | 18.92 | 0.06 | 44.117 | 58.0 | 1.78 % | ND | 8.16 % | ND | ND | ND | | | |
| | 238 | RMG315 | 8 | C57Bl/6 | Male | Mock | 30 | 72mg/kg/day | Therapeutic (23-30dpi) | | 2.68 | 18.20 | 0.06 | 48 | 76.0 | 26.7 % | ND | 74.3 % | ND | ND | ND | | | |
| | 239 | RMG316 | 8 | C57Bl/6 | Male | Mock | 30 | 72mg/kg/day | Therapeutic (23-30dpi) | | 2.25 | 22.23 | 0.07 | 53 | 51.0 | 12.0 % | ND | 60.0 % | ND | ND | ND | | | |
| | 240 | RMG317 | 8 | C57Bl/6 | Male | MA30 | 30 | Veh | Therapeutic (23-30dpi) | | 4.74 | 6.87 | 0.02 | 48 | 37.0 | 2.59 % | ND | 63.6 % | ND | ND | ND | | | |
| | 241 | RMG318 | 8 | C57Bl/6 | Male | MA30 | 30 | Veh | Therapeutic (23-30dpi) | | 3.80 | 8.58 | 0.03 | 50 | 39.0 | 1.76 % | ND | 78.2 % | ND | ND | ND | | | |
| | 242 | RMG319 | 8 | C57Bl/6 | Male | MA30 | 30 | Veh | Therapeutic (23-30dpi) | | 4.54 | 8.30 | 0.03 | 49 | 47.0 | 20.0 % | ND | 88.2 % | ND | ND | ND | | | |
| | 243 | RMG320 | 8 | C57Bl/6 | Male | MA30 | 30 | Veh | Therapeutic (23-30dpi) | | 3.01 | 6.82 | 0.02 | 52 | 53.0 | 31.6 % | ND | 88.9 % | ND | ND | ND | | | |
| | 244 | RMG321 | 8 | C57Bl/6 | Male | MA30 | 30 | 8mg/kg/day | Therapeutic (23-30dpi) | | 2.26 | 24.25 | 0.08 | 50 | 59.0 | 3.38 % | ND | 68.6 % | ND | ND | ND | | | |
| | 245 | RMG322 | 8 | C57Bl/6 | Male | MA30 | 30 | 8mg/kg/day | Therapeutic (23-30dpi) | | 3.27 | 18.80 | 0.06 | 34 | 44.0 | 2.38 % | ND | 76.0 % | ND | ND | ND | | | |
| | 246 | RMG323 | 8 | C57Bl/6 | Male | MA30 | 30 | 8mg/kg/day | Therapeutic (23-30dpi) | | 2.67 | 20.90 | 0.07 | 51.61 | 47.0 | 20.3 % | ND | 84.6 % | ND | ND | ND | | | |
| | 247 | RMG324 | 8 | C57Bl/6 | Male | MA30 | 30 | 24mg/kg/day | Therapeutic (23-30dpi) | | 2.63 | 18.30 | 0.06 | 71 | 57.0 | 1.16 % | ND | 66.5 % | ND | ND | ND | | | |
| | 248 | RMG325 | 8 | C57Bl/6 | Male | MA30 | 30 | 24mg/kg/day | Therapeutic (23-30dpi) | | 2.31 | 25.75 | 0.09 | 50 | 72.0 | 3.01 % | ND | 67.1 % | ND | ND | ND | | | |
| | 249 | RMG326 | 8 | C57Bl/6 | Male | MA30 | 30 | 24mg/kg/day | Therapeutic (23-30dpi) | | 1.73 | 27.07 | 0.09 | 75.4 | 86.0 | 22.8 % | ND | 84.6 % | ND | ND | ND | | | |
| | 250 | RMG327 | 8 | C57Bl/6 | Male | MA30 | 30 | 24mg/kg/day | Therapeutic (23-30dpi) | | 3.64 | 12.42 | 0.04 | 32.31 | 62.0 | 17.3 % | ND | 71.0 % | ND | ND | ND | | | |
| | 251 | RMG328 | 8 | C57Bl/6 | Male | MA30 | 30 | 72mg/kg/day | Therapeutic (23-30dpi) | | 2.92 | 16.50 | 0.06 | 41.07 | 62.0 | 7.88 % | ND | 89.4 % | ND | ND | ND | | | |
| | 252 | RMG329 | 8 | C57Bl/6 | Male | MA30 | 30 | 72mg/kg/day | Therapeutic (23-30dpi) | | ND | ND | ND | ND | ND | | ND | | ND | ND | ND | | | |
| | 253 | RMG330 | 8 | C57Bl/6 | Male | MA30 | 30 | 72mg/kg/day | Therapeutic (23-30dpi) | | 3.35 | 14.28 | 0.05 | 45.125 | 58.0 | 18.5 % | ND | 69.8 % | ND | ND | ND | | | |
| | 254 | RMG331 | 8 | C57Bl/6 | Male | MA30 | 30 | 72mg/kg/day | Therapeutic (23-30dpi) | | 3.27 | 16.38 | 0.05 | 42.37 | 61.0 | 6.67 % | ND | *0 % | ND | ND | ND | | | |
